# The stress-activated MAP kinase Mpk1 regulates the assembly and composition of heat-induced stress granules

**DOI:** 10.64898/2026.12.18.775319

**Authors:** Megan M. Mitchem, Emma Light-Gregory, Jessica Shivas, Andrew W. Truman

## Abstract

Stress granules regulate intracellular signaling through the sequestration of signaling proteins, yet how signaling enzymes themselves contribute to granule assembly and organization remains poorly understood. Here, we identify a previously unrecognized role for Mpk1 (Slt2), the terminal MAP kinase of the cell wall integrity pathway in Saccharomyces cerevisiae, in the organization of heat-induced stress granules. Mpk1 condensation was selective for heat stress and occurred independently of its catalytic activity and canonical upstream activation by Bck1. Unexpectedly, the isolated kinase domain was sufficient for condensation, whereas the intrinsically disordered C-terminal extension was dispensable. Mpk1 assembled concurrently with the conserved ATPase Ola1 and preceded the appearance of Pab1-positive granules. Loss of Ola1 almost completely abolished Mpk1 condensation, while loss of Mpk1 altered the persistence of Ola1 assemblies and the kinetics of Pab1 recruitment. Strikingly, enforced nuclear export of Mpk1 enhanced its condensation while almost completely abolishing Pab1 assembly, revealing a separation between Mpk1 condensation and multicomponent stress granule formation. Together, these findings establish a role for Mpk1 in the temporal and spatial organization of stress granules and suggest that stress-activated kinases can actively shape the molecular composition of the assemblies into which they partition.

## Introduction

In the budding yeast *Saccharomyces cerevisiae*, untranslated mRNAs, RNA-binding proteins and translation initiation factors assemble into cytoplasmic stress granules within minutes of severe heat shock (Grousl et al., 2013, 2009). Recruitment to these assemblies can change the activity of signaling proteins. For example, sequestration of the TORC1 kinase complex in stress granules delays its reactivation during recovery from heat shock (Takahara and Maeda, 2012). Less is known about how stress-activated kinases influence the timing of granule assembly and the recruitment of individual proteins. Pab1 promotes translation initiation by binding the poly(A) tails of mRNAs. During heat shock, Pab1 accumulates in stress granules alongside the conserved Obg-family ATPase Ola1 (Wallace et al., 2015). Pab1 is itself sensitive to changes in temperature and pH, and mutations that impair its condensation reduce yeast fitness during prolonged heat stress (Riback et al., 2017). Ola1 also assembles in response to heat and promotes the resumption of protein synthesis during recovery (Dannenmaier et al., 2021). A link between Ola1 and stress signaling has emerged in the fission yeast *Schizosaccharomyces pombe*, where Ola1 binds the mitogen-activated protein kinase (MAPK) Pmk1 and its upstream kinase Pek1, suppressing Pmk1 signaling (Luo et al., 2025).

In budding yeast, Mpk1 (Slt2), the ortholog of Pmk1, coordinates the cell wall integrity (CWI) response to heat and other stresses (Kamada et al., 1995; Levin, 2005). In the canonical CWI pathway, cell surface sensors signal through the GTPase Rho1 and protein kinase C (Pkc1) to activate Bck1. Bck1 in turn activates the redundant MAPK kinases Mkk1 and Mkk2, which phosphorylate Mpk1 (Levin, 2011). Heat shock also promotes the assembly of a signaling complex that transiently recruits the MAPK Hog1 and provides an additional route to Mpk1 activation (Liu and Levin, 2027). How these changes in signaling relate to the redistribution of proteins into stress granules remains unclear. During cell wall stress, Mpk1 catalytic activity is required for the formation of processing bodies (P-bodies) containing the mRNA decapping enzyme Dcp2 (García et al., 2019). The CWI pathway also promotes proteasome granule formation following respiratory growth (Waite and Roelofs, 2022). These studies leave unresolved whether Mpk1 itself enters cytoplasmic granules during heat shock and whether its recruitment is specific to heat or accompanies Mpk1 activation more generally. Two features of Mpk1 suggest distinct ways in which it might associate with stress granules. Mpk1 has a glutamine-rich C-terminal extension (Soler et al., 1995) that is predicted to be intrinsically disordered. Such regions can promote granule assembly through multiple weak interactions (Protter et al., 2018). The N-terminal kinase domain offers a second potential route to recruitment. In MAPKs, activation-loop phosphorylation remodels surfaces involved in protein docking (Canagarajah et al., 1997; Lee et al., 2004). In Mpk1, phosphorylation enables binding to the transcription factor Swi4 even when the kinase is catalytically inactive (Kim et al., 2008; Truman et al., 2009). The kinase domain could therefore contribute to recruitment independently of its ability to phosphorylate substrates.

Here, we investigated how heat stress alters the localization of Mpk1 and how Mpk1, in turn, influences stress granule assembly. We show that the kinase domain alone is sufficient for recruitment to heat-induced foci and that this recruitment does not require catalytic activity. Mpk1 also influences the timing of granule assembly and the distribution of proteins among individual granules. Together, these findings reveal a previously unrecognized role for a stress-activated MAP kinase in shaping the assemblies to which it is recruited.

## Results

### Heat selectively induces the recruitment of Mpk1 to Pab1- and Ola1-positive assemblies

Although the mechanisms governing Mpk1 activation in response to environmental stress have been extensively characterized (de Nobel et al., 2000; Kamada et al., 1995; Kim et al., 2008; Truman et al., 2007), considerably less is known about how these stimuli influence its subcellular distribution. To determine whether Mpk1 associates with stress granules during heat shock, we examined Mpk1-GFP localization in yeast expressing endogenously tagged Pab1-mKate2 and Ola1-BFP2, two established components of heat-induced stress granules (Dannenmaier et al., 2021; Riback et al., 2017; Wallace et al., 2015). Under unstressed conditions (25 °C), Mpk1-GFP exhibited diffuse cytoplasmic localization with modest nuclear enrichment, consistent with its previously characterized nucleocytoplasmic distribution (Levin, 2005; van Drogen and Peter, 2002a). Pab1 and Ola1 were distributed diffusely throughout the cytoplasm (Figure 1A).

**Figure 1.**
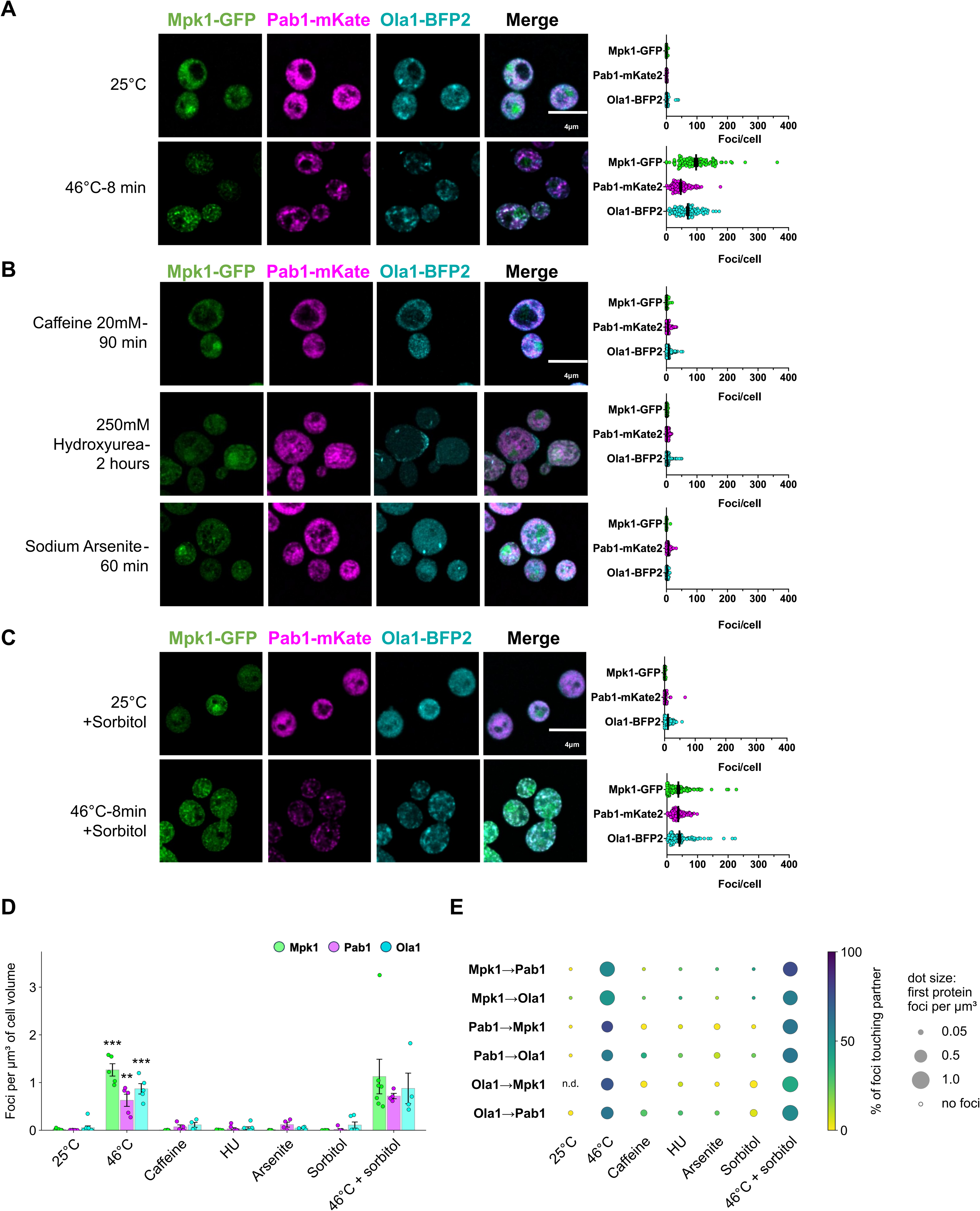
Heat shock recruits Mpk1 to Pab1- and Ola1-positive foci. **(A)** Mpk1-GFP, Pab1-mKate2 and Ola1-BFP2 at 25 °C and after 8 min at 46 °C. **(B)** Cells treated at 25 °C with 20 mM caffeine (90 min), 250 mM hydroxyurea (2 h) or 1 mM sodium arsenite (60 min). **(C)** Cells in 1 M sorbitol before and after heat shock. In **(A–C)**, each dot represents one cell. **(D)** Foci per µm³ of cell volume. Each dot represents one image. With sorbitol at 46 °C, 4 of 7 images included all three channels and 3 included GFP alone. **(E)** Dot size indicates foci density of the first protein and color indicates the percentage of its foci touching or overlapping the second protein’s foci. Open circles indicate no foci of the first protein. n.d., distance unavailable. Mean ± SEM. Two-sided Welch’s t-tests with Holm correction for multiple comparisons. \*\**p* < 0.01, \*\*\**p* < 0.001. Scale bars, 4 µm.

Exposure to 46 °C for 8 min induced a striking redistribution of all three proteins into discrete cytoplasmic foci (Figure 1A). Quantification revealed an approximately 88-fold increase in Mpk1 foci density, accompanied by significant increases in Pab1 and Ola1 foci (Figure 1D). Spatial analysis revealed that 78% of Pab1 foci and 74% of Ola1 foci contacted or overlapped an Mpk1 focus. Conversely, 53% and 47% of Mpk1 foci contacted or overlapped Pab1 and Ola1 foci, respectively (Figure 1E). These observations indicate that Mpk1 associates extensively with heat-induced stress granules and suggest heterogeneity in the composition of Mpk1-containing assemblies.

To establish whether this redistribution is a general consequence of Mpk1 activation, we examined the effects of caffeine and hydroxyurea (HU), two well-characterized non-thermal activators of Mpk1 (Liu and Levin, 2018; Truman et al., 2009). Neither caffeine nor HU induced appreciable Mpk1 foci formation or significantly altered the distribution of Pab1 or Ola1 (Figure 1B,D). Similarly, sodium arsenite, a potent inducer of stress granule assembly in mammalian cells (Kedersha et al., 2005), failed to induce Mpk1 or Ola1 foci. Although arsenite promoted some redistribution of Pab1, the increase in foci density was variable and did not reach statistical significance (Figure 1B,D). Heat-induced activation of the CWI pathway has been attributed in part to increased mechanical stress on the cell envelope, which can be alleviated by osmotic stabilization (Kamada et al., 1995; Kim and Levin, 2011; Levin, 2011). We therefore examined whether osmotic support with 1 M sorbitol could suppress heat-induced Mpk1 foci formation. Sorbitol alone did not induce Mpk1 foci at 25 °C and had no significant effect on the heat-induced assembly of Mpk1, Pab1 or Ola1 (Figure 1C,D).

Together, these findings identify Mpk1 as a component of heat-induced stress granules and indicate that its recruitment is a selective response to elevated temperature that is distinguishable from other forms of CWI pathway activation.

### Protein misfolding and membrane perturbation do not induce Mpk1 foci

Heat is a pleiotropic stress, causing protein misfolding, membrane fluidization, and cytosolic acidification (De Filippi et al., 2007; Kamada et al., 1995; Triandafillou et al., 2020). To tease out which aspect of heat stress may be promoting Mpk1 foci formation we first examined the effects of protein misfolding and membrane perturbation independently of elevated temperature. The proline analog azetidine-2-carboxylic acid (AZC) is incorporated into newly synthesized proteins, disrupting their folding and activating a subset of the heat shock response(Trotter et al., 2002). Despite prolonged exposure to AZC, Mpk1 remained diffusely distributed throughout the cell, with foci density comparable to that of unstressed cells. Pab1 and Ola1 exhibited small, statistically nonsignificant increases in foci density (Figure 2A,D). These findings indicate that AZC-induced protein misfolding alone is insufficient to drive Mpk1 assembly. We next examined the effects of chlorpromazine (CPZ), a cationic amphiphile that perturbs membrane organization and activates CWI signaling (De Filippi et al., 2007; Kamada et al., 1995). CPZ treatment produced only sporadic Mpk1, Pab1 and Ola1 foci, with no significant increase in foci density for any of the three proteins (Figure 2A,D). Together, these results indicate that neither chemically induced protein misfolding nor membrane perturbation alone recapitulates the extensive redistribution of Mpk1 observed during heat shock.

**Figure 2.**
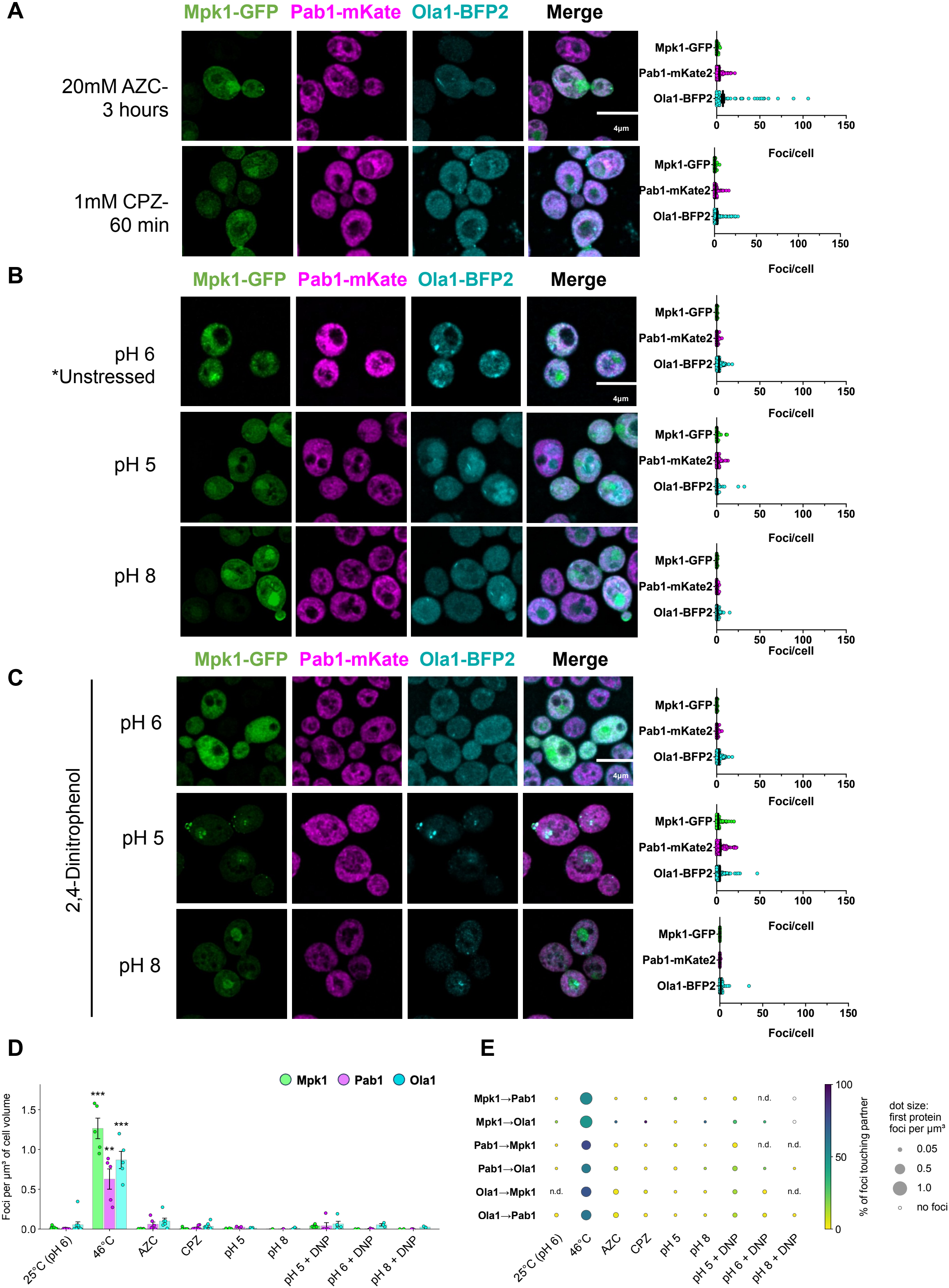
Protein misfolding, membrane perturbation and pH changes do not reproduce heat-induced Mpk1 assembly. **(A)** Cells treated with 20 mM azetidine-2-carboxylic acid (3 h) or 1 mM chlorpromazine (60 min). **(B, C)** Cells incubated for 15 min at pH 5, 6 or 8 without **(B)** or with **(C)** 2 mM 2,4-dinitrophenol. Treatments were at 25 °C. Plots show foci per cell. **(D, E)** Foci density and pairwise overlap as in Figure 1D,E. Heat shock (46 °C, 8 min) served as a positive control. he untreated pH 6 control is shared with Figures 1D, 3D, 4C, 5C and 6C, and the 46 °C positive control with Figures 1D, 3D, 4C, 6C and 7A. Mean ± SEM. Two-sided Welch’s t-tests with Holm correction for multiple comparisons. \*\**p* < 0.01, \*\*\**p* < 0.001. Scale bars, 4 µm.

### Cytosolic acidification alone is insufficient to drive robust Mpk1 condensation

Heat shock in budding yeast promotes transient cytosolic acidification, which contributes to the regulation of the cellular heat shock response (Munder et al., 2016; Triandafillou et al., 2020). Changes in intracellular pH can also influence the condensation of stress-responsive proteins, including Pab1, whose phase behavior is sensitive to both temperature and pH (Riback et al., 2017). We therefore examined whether cytosolic acidification is sufficient to promote Mpk1 condensation independently of elevated temperature. Reducing the extracellular pH from 6 to 5 had no detectable effect on the assembly of Mpk1, Pab1 or Ola1 (Figure 2B,D). As yeast cells maintain cytosolic pH homeostasis across a range of extracellular pH values, we used the protonophore 2,4-dinitrophenol (DNP) to promote equilibration of intracellular and extracellular pH. Treatment with DNP at pH 5 resulted in a small, statistically nonsignificant increase in Mpk1 foci density, corresponding to approximately 3.1% of that observed following heat shock. Essentially no Mpk1 foci were detected following DNP treatment at either pH 6 or pH 8 (Figure 2C,D). Colocalization among the three proteins was correspondingly low under all of these conditions (Figure 2E). Only at 46 °C were the percentages supported by substantial numbers of foci; in the remaining conditions between 0 and 269 Mpk1 foci were detected per condition, against 10,694 at 46 °C, and several protein pairs could not be scored at all because one channel contained no foci. Together, these findings indicate that cytosolic acidification alone is insufficient to recapitulate the extensive condensation of Mpk1 induced by heat shock, although a contribution of intracellular pH to the temperature dependence of Mpk1 assembly remains possible.

### The N-terminal kinase domain of Mpk1 is sufficient for heat-induced foci

Intrinsically disordered regions (IDRs) frequently contribute to biomolecular condensation through multivalent interactions that promote the assembly of proteins and RNA into membraneless compartments (Protter et al., 2018; Vandelli et al., 2022; Zhu et al., 2020). Mpk1 contains a highly conserved N-terminal kinase domain followed by a glutamine-rich, low-complexity C-terminal extension that is predicted to be intrinsically disordered and to have an increased binding potential (Erdős et al., 2025; Erdős and Dosztányi, 2024; Soler et al., 1995) (Figure 3A). Given the established contribution of IDRs to stress granule recruitment, we hypothesized that this C-terminal extension mediates the heat-induced condensation of Mpk1. To determine the contribution of each domain to Mpk1 assembly, we expressed GFP-tagged truncation variants comprising either the N-terminal kinase domain (NT, residues 1–361) or the C-terminal disordered region (CT, residues 362–484) and examined their localization following heat shock at 46 °C for 8 min. Unexpectedly, the isolated kinase domain readily formed cytoplasmic foci at a density comparable to that of full-length Mpk1 (Figure 3B,D). In contrast, the isolated C-terminal region remained diffusely distributed throughout the cell, with no detectable foci following heat shock (Figure 3C,D). Expression of either truncation variant had no significant effect on heat-induced Pab1 foci formation. However, while Ola1 foci density was comparable to wild type in cells expressing the isolated kinase domain, cells expressing the C-terminal region exhibited an approximately 70% reduction in Ola1 foci density (Figure 3D). Colocalization analysis supported this conclusion: 72% of Pab1 foci and 82% of Ola1 foci contacted or overlapped a focus of the isolated kinase domain, comparable to the 78% and 74% observed with full-length Mpk1, whereas cells expressing the C-terminal region retained wild-type levels of Pab1–Ola1 association in the absence of any Mpk1 signal (Figure 3E). Together, these findings establish that the intrinsically disordered C-terminal extension of Mpk1 is neither necessary nor sufficient for heat-induced foci formation. Instead, the determinants of Mpk1 condensation reside within its N-terminal kinase domain, which also contributes to the efficient assembly of Ola1 during heat stress.

**Figure 3.**
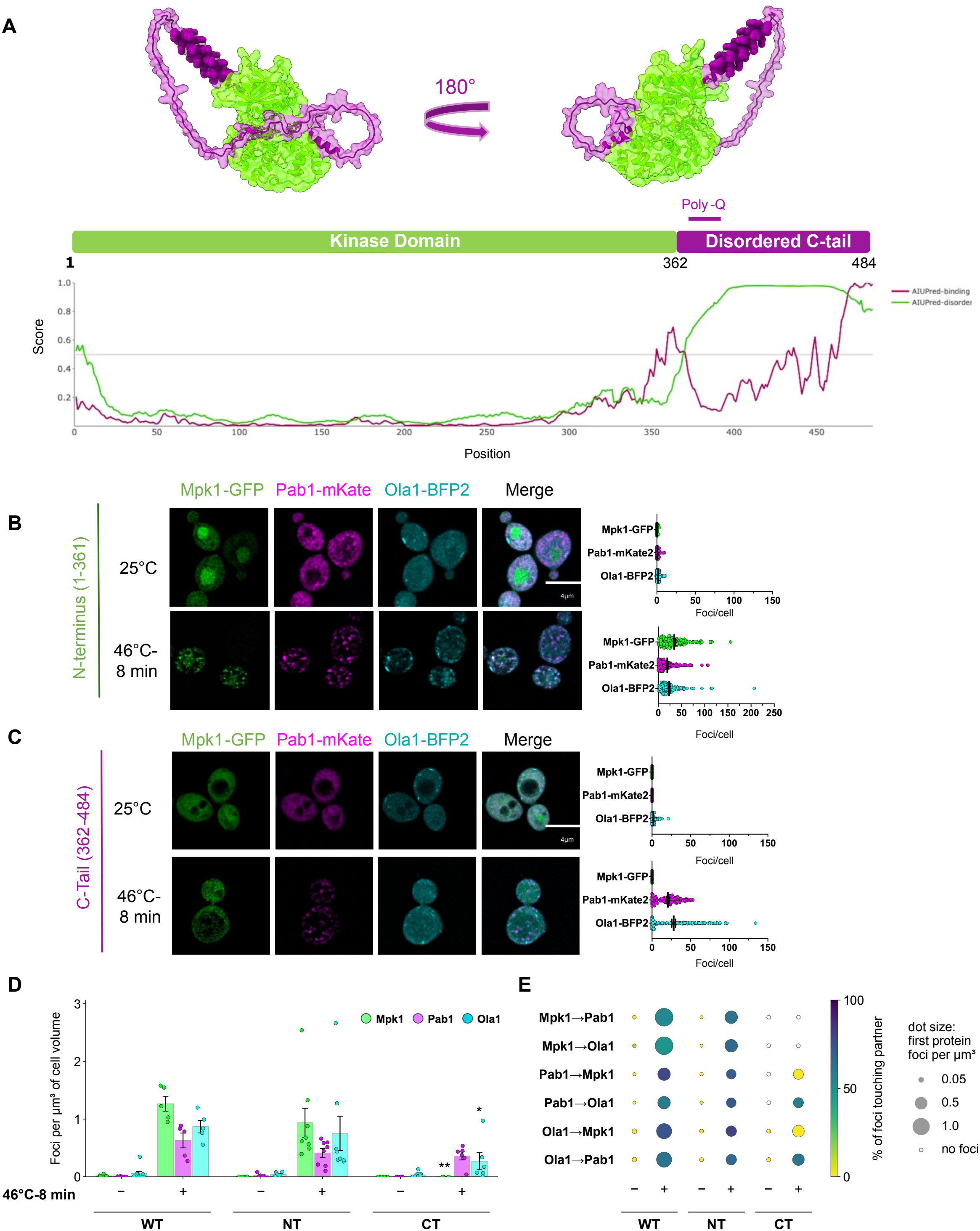
The Mpk1 kinase domain is sufficient for heat-induced foci formation. **(A)** AlphaFold model of Mpk1 in two orientations, domain map and AIUPred disorder and binding scores. The horizontal line marks the disorder threshold (0.5). **(B, C)** GFP-tagged kinase domain (NT, residues 1–361) or C-terminal tail (CT, residues 362–484) at 25 °C and after 8 min at 46 °C. Right, foci per cell. **(D, E)** Foci density and pairwise overlap as in Figure 1D,E. Images (cells) at 25 and 46 °C, respectively, were WT 9 (119) and 5 (110), NT 6 (131) and 8 (185), CT 8 (102) and 6 (147). Mean ± SEM. Two-sided Welch’s t-tests versus WT at 46 °C with Holm correction. \**p* < 0.05, \*\**p* < 0.01. Scale bars, 4 µm.

### Heat-induced condensation of Mpk1 does not require kinase activity

The unexpected finding that the isolated kinase domain is sufficient for heat-induced Mpk1 condensation prompted us to investigate the contribution of kinase activity to this process. Mpk1 is activated through dual phosphorylation of threonine 190 and tyrosine 192 within the conserved TEY motif of its activation loop by the upstream MAPKKs Mkk1 and Mkk2 (Kamada et al., 1995). Structural studies of MAP kinases have demonstrated that activation-loop phosphorylation induces extensive conformational rearrangements that influence both catalytic activity and the accessibility of protein interaction surfaces (Canagarajah et al., 1997; Lee et al., 2004). Indeed, Mpk1 possesses several well-characterized non-catalytic functions, including the regulation of FKS2 transcription through its phosphorylation-dependent interaction with the transcription factor Swi4 (Kim et al., 2008; Millson et al., 2022; Truman et al., 2009). To distinguish the contributions of catalytic activity and activation-loop phosphorylation to Mpk1 condensation, we examined two well-characterized Mpk1 mutants. Substitution of the conserved ATP-binding lysine with arginine (K54R) abolishes catalytic activity while retaining the capacity for activation-loop phosphorylation. Conversely, substitution of both phosphoacceptor residues within the activation loop (T190A/Y192F, hereafter TAYF) prevents dual phosphorylation and the associated conformational transition (Kim et al., 2008; Truman et al., 2009). Following heat shock at 46 °C for 8 min, catalytically inactive Mpk1-K54R readily formed cytoplasmic foci, with no significant difference in foci density relative to wild-type Mpk1 (Figure 4A,C). Mpk1-TAYF also retained the ability to form heat-induced foci, although their density was reduced by approximately 50% relative to wild type (Figure 4B,C). Neither mutation significantly affected Pab1 foci formation. Interestingly, both K54R and TAYF reduced Ola1 foci density by more than 50%, despite retaining substantial Mpk1 foci formation (Figure 4C). The foci that did form remained extensively associated with one another (Figure 4D).

**Figure 4.**
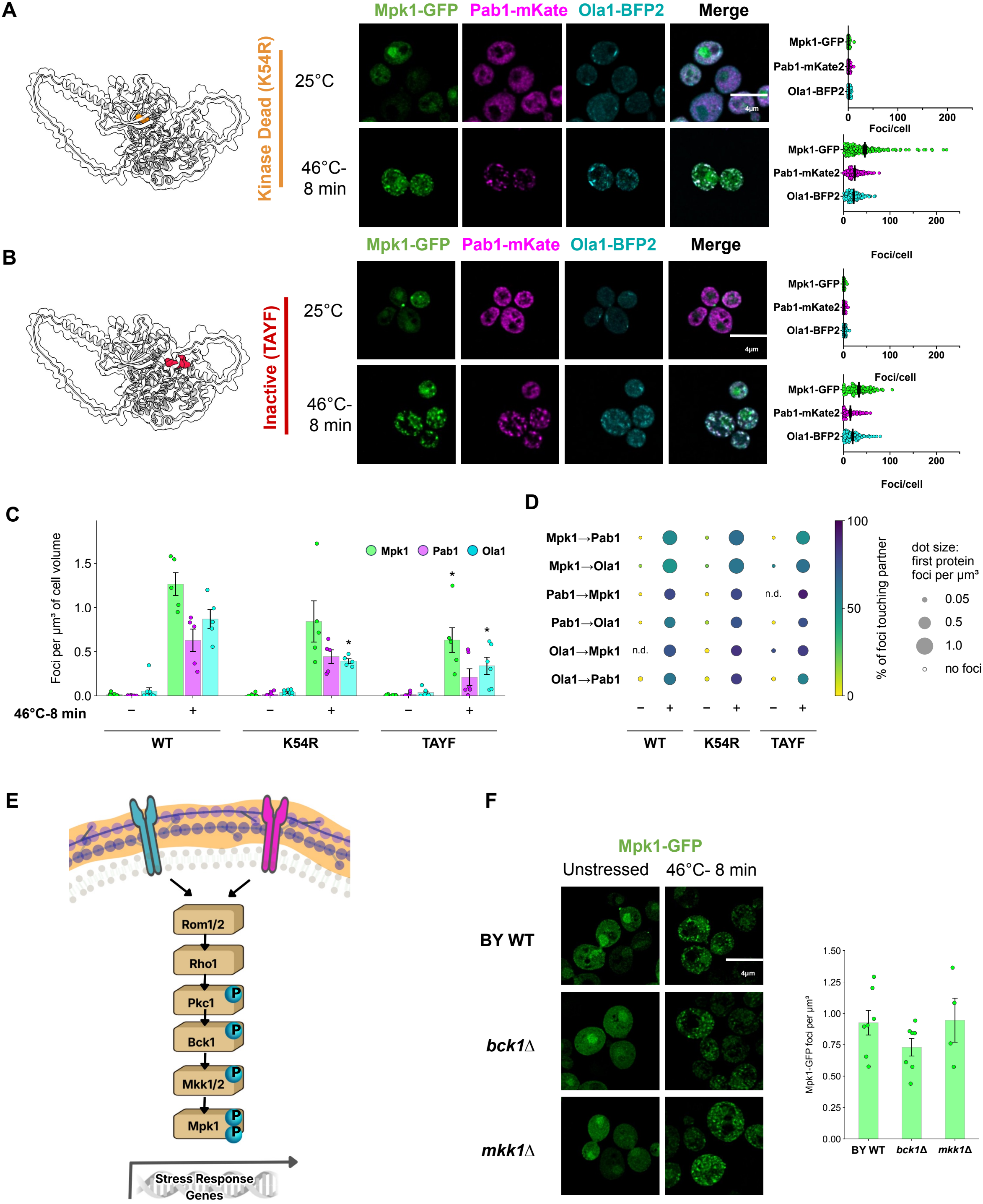
Mpk1 forms heat-induced foci in the absence of catalytic activity, Bck1 or Mkk1. (A, B) Structural models, fluorescence images and foci per cell for kinase-dead Mpk1-K54R (A) and the activation-loop mutant Mpk1-T190A/Y192F (TAYF, B) at 25 °C and after 8 min at 46 °C. **(C, D)** Foci density and pairwise overlap as in Figure 1D,E. Images (cells) at 25 and 46 °C, respectively, were WT 9 (119) and 5 (110), K54R 9 (136) and 5 (155), TAYF 7 (121) and 6 (115). **(E)** Cell wall integrity pathway. **(F)** Mpk1-GFP localization before and after heat shock and foci density at 46 °C in BY4741 WT (7 images, 121 cells), *bck1*Δ (7 images, 128 cells) and *mkk1*Δ (4 images, 175 cells). Mean ± SEM. Two-sided Welch’s t-tests versus the corresponding WT at 46 °C with Holm correction. \**p* < 0.05. Scale bars, 4 µm.

In K54R and TAYF cells respectively, 78% and 92% of Pab1 foci and 86% and 82% of Ola1 foci contacted or overlapped an Mpk1 focus, compared with 78% and 74% in wild type, indicating that both mutations reduce the number of Ola1 foci without dissolving the association between the three proteins. Together, these findings establish that Mpk1 catalytic activity is dispensable for heat-induced condensation and suggest that phosphorylation-dependent conformational changes within the kinase domain may promote efficient Mpk1 assembly. The sensitivity of Ola1 foci formation to both mutations further suggests that Mpk1 condensation and its contribution to Ola1 assembly have distinct regulatory requirements.

### Heat-induced Mpk1 condensation is independent of Bck1 and Mkk1

Canonical activation of Mpk1 occurs through a conserved three-tiered MAPK cascade in which the MAPKKK Bck1 activates the functionally redundant MAPKKs Mkk1 and Mkk2, which subsequently phosphorylate Mpk1 (Figure 4E) (Kamada et al., 1995; Kim and Levin, 2011; Levin, 2011). In addition to their catalytic functions, physical interactions between successive components of MAPK cascades contribute to the spatial organization of signaling complexes. Mpk1 interacts directly with both Mkk1 and Mkk2 (Soler et al., 1995), and recruitment of Mpk1 and Mkk1 to sites of polarized growth is mediated by the scaffold protein Spa2 (van Drogen and Peter, 2002b). More recently, heat shock has been shown to promote the assembly of a multiprotein signaling complex that contributes to Mpk1 activation (Liu and Levin, 2027). Although our findings established that Mpk1 catalytic activity is dispensable for heat-induced condensation, they did not exclude the possibility that upstream CWI kinases facilitate Mpk1 recruitment through phosphorylation-dependent mechanisms or by providing a physical scaffold for assembly. To distinguish these possibilities, we examined the localization of Mpk1-GFP in yeast strains individually lacking *BCK1* or *MKK1* following heat shock at 46 °C for 8 min. Deletion of *BCK1* resulted in a modest reduction in Mpk1 foci density that did not reach statistical significance. Similarly, deletion of *MKK1* had no significant effect on heat-induced Mpk1 foci formation, with both deletion strains retaining extensive cytoplasmic assemblies following heat shock (Figure 4F). These findings demonstrate that neither Bck1 nor Mkk1 is individually required for heat-induced Mpk1 condensation. The persistence of Mpk1 foci in *bck1*Δ cells further indicates that assembly can occur independently of canonical Bck1-mediated signaling and any essential scaffolding contribution from Bck1. However, the functional redundancy of Mkk1 and Mkk2 leaves open the possibility that these MAPKKs contribute collectively to Mpk1 assembly through catalytic or structural mechanisms.

### Mpk1 is a component of heat-induced stress granules

A defining feature of stress granule assembly is its sensitivity to the availability of non-translating mRNAs released from polysomes during stress (Balagopal and Parker, 2009; Buchan et al., 2008). This property provides a means of distinguishing stress granules from other heat-induced protein assemblies. Cycloheximide inhibits translation elongation by stabilizing ribosomes on mRNA, thereby limiting the availability of untranslated mRNAs for stress granule assembly. Conversely, puromycin promotes premature translation termination and polysome disassembly, increasing the pool of non-translating mRNAs (Buchan et al., 2008; Kedersha et al., 2005). In budding yeast, cycloheximide suppresses stress granule formation in response to several environmental stresses, including heat shock (Buchan et al., 2008; Grousl et al., 2009; Wallace et al., 2015). To determine whether heat-induced Mpk1 assemblies exhibit this characteristic property of stress granules, we examined the effects of these translation inhibitors on Mpk1, Pab1 and Ola1 localization. Pretreatment with cycloheximide almost completely abolished heat-induced foci formation by all three proteins, reducing Mpk1, Pab1 and Ola1 foci density by more than 98% relative to heat-shocked controls (Figure 5—figure supplement 1A). Treatment with puromycin alone at 25 °C was insufficient to induce detectable assembly of any of the three proteins (Figure 5—figure supplement 1B). The pronounced sensitivity of Mpk1 foci formation to polysome stabilization, together with the extensive colocalization of Mpk1 with Pab1 and Ola1 during heat shock, supports the identification of Mpk1 as a bona fide component of heat-induced stress granules.

### Mpk1 influences the persistence of Ola1 foci and the timing of Pab1 accumulation

Stress granule assembly is a dynamic, multistep process involving the sequential recruitment of proteins and RNA into cytoplasmic assemblies (Buchan et al., 2008; Glauninger et al., 2025; Grousl et al., 2013). In budding yeast, several components of the translation machinery form discrete cytoplasmic foci prior to the appearance of canonical stress granule markers (Grousl et al., 2013). Similarly, Ola1 undergoes condensation at temperatures below those required for detectable assembly of the stress granule marker Pub1 (Dannenmaier et al., 2021). To determine whether Mpk1, Ola1 and Pab1 assemble at different times during heat shock, we followed Mpk1, Pab1 and Ola1 in wild-type cells, and Pab1 and Ola1 in *mpk1*Δ cells, for 60 min at 42 °C.

This milder heat shock allowed us to resolve differences in the timing of foci formation that were difficult to distinguish after 8 min at 46 °C. In wild-type cells, Mpk1 and Ola1 formed cytoplasmic foci within 10 min of heat shock, while Pab1 remained predominantly diffuse (Figure 5A,C). Many Mpk1 foci already contacted or overlapped Ola1 foci at this time. By 15 min, Pab1 foci were readily apparent and frequently overlapped Mpk1 and Ola1 foci (Figure 5E). Mpk1 foci density then remained relatively stable, whereas Ola1 foci density peaked at 45 min (Figure 5C).

**Figure 5.**
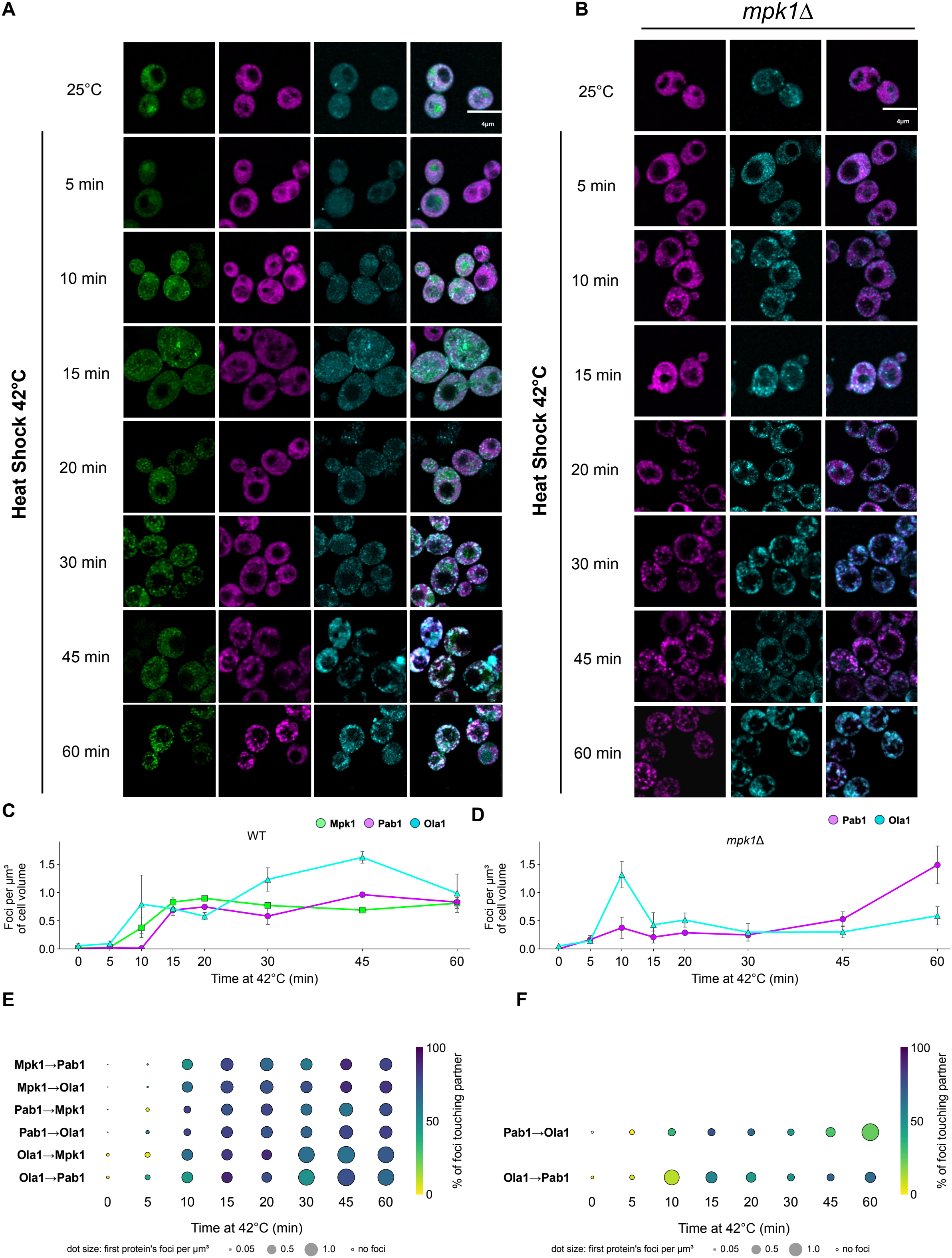
Mpk1 influences the persistence of Ola1 foci and the timing of Pab1 accumulation. **(A, B)** Pab1-mKate2 and Ola1-BFP2 in cells expressing FLAG-Mpk1-GFP (WT, A) or carrying empty vector pAG413 (*mpk1*Δ, B) at 25 °C and during heat shock at 42 °C. **(C, D)** Foci density in WT and *mpk1*Δ cells, respectively. Time zero corresponds to 25 °C. Points show mean ± SEM across 3–9 images (102–406 cells) per strain and time point. **(E, F)** Pairwise overlap in WT and *mpk1*Δ cells, respectively, as in Figure 1E. Scale bars, 4 µm.

Given the early overlap between Mpk1 and Ola1 foci, we asked whether Mpk1 influences the assembly of Ola1 and Pab1. In *mpk1*Δ cells, Ola1 foci formed as rapidly as in wild-type cells but peaked at 10 min and declined sharply thereafter (Figure 5B–D). Pab1 foci appeared earlier in *mpk1*Δ cells than in wild-type cells. However, Pab1 foci density was lower in *mpk1*Δ cells midway through the time course before exceeding wild-type levels by 60 min (Figure 5C,D). Pab1 and Ola1 foci still overlapped in the absence of Mpk1 (Figure 5F). Together, these observations suggest that Mpk1 helps sustain Ola1 foci and influences the timing of Pab1 accumulation during heat shock.

### Nucleocytoplasmic partitioning of Mpk1 regulates the assembly of stress granule components

Mpk1 undergoes dynamic redistribution between the nucleus and cytoplasm, enabling it to coordinate diverse cellular responses through interactions with spatially distinct substrates and regulatory proteins (Levin, 2005; van Drogen and Peter, 2002a). Given the early recruitment of Mpk1 to heat-induced cytoplasmic assemblies, we examined whether its subcellular distribution influences its ability to condense and contribute to stress granule organization. To manipulate the nucleocytoplasmic distribution of Mpk1, we generated two localization variants of FLAG-Mpk1-GFP. To promote nuclear accumulation, two copies of the classical SV40 large T antigen nuclear localization signal (NLS) were fused to Mpk1 (Mpk1-NLS) (Kalderon et al., 1984; Wen et al., 1995). Conversely, to promote cytoplasmic accumulation, two tandem copies of the leucine-rich nuclear export signal (NES) derived from the protein kinase A inhibitor (PKI) were appended to Mpk1 (Mpk1-NES) (Kalderon et al., 1984; Wen et al., 1995). Promoting cytoplasmic accumulation of Mpk1 produced a markedly different phenotype. Mpk1-NES formed more than twice as many heat-induced foci as wild-type Mpk1, while Ola1 foci density remained statistically unchanged (Figure 6A,C,D). Despite the enhanced assembly of Mpk1-NES, Pab1 foci formation was almost completely abolished. This observation demonstrates that extensive Mpk1 assembly alone is insufficient to support Pab1 recruitment during heat stress.

**Figure 6.**
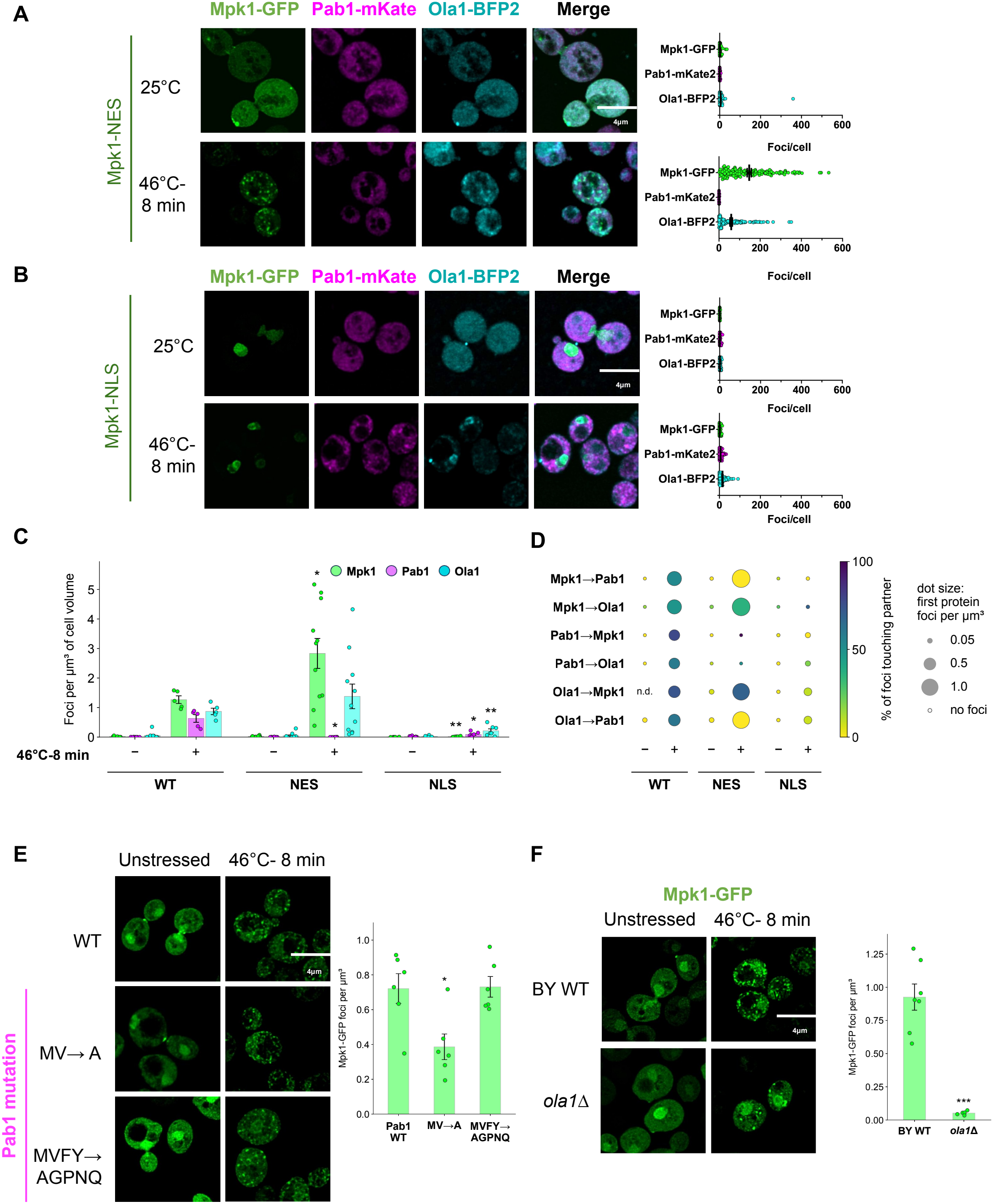
Mpk1 localization influences Pab1 and Ola1 assembly. **(A, B)** Mpk1-GFP bearing nuclear export (NES, A) or nuclear localization signals (NLS, B) at 25 °C and after 8 min at 46 °C. Right, foci per cell. **(C, D)** Foci density and pairwise overlap as in Figure 1D,E. Images (cells) at 25 and 46 °C, respectively, were WT 9 (119) and 5 (110), NES 11 (147) and 11 (144), NLS 10 (102) and 7 (103). **(E, F)** Mpk1-GFP localization before and after heat shock and foci density at 46 °C in **(E)** diploids carrying WT Pab1, MV→A or MVFY→AGPNQ (6 images each, 137, 123 and 154 cells, respectively) and **(F)** BY4741 WT (7 images, 121 cells) and *ola1*Δ (5 images, 113 cells). Mean ± SEM. Two-sided Welch’s t-tests versus the corresponding WT at 46 °C with Holm correction in **(C, E)**. \**p* < 0.05, \*\**p* < 0.01, \*\*\**p* < 0.001. Scale bars, 4 µm.

Nuclear targeting of Mpk1 almost completely abolished heat-induced Mpk1 foci formation. Following heat shock at 46 °C for 8 min, Mpk1-NLS accumulated diffusely within the nucleus, accompanied by significant reductions in both Pab1 and Ola1 foci density (Figure 6B–D). Strikingly, nuclear accumulation of Mpk1-NLS was accompanied by a redistribution of Ola1 into the nucleus, suggesting that the subcellular localization of these two proteins is functionally coupled. Together, these findings identify the nucleocytoplasmic distribution of Mpk1 as an important determinant of both its own condensation and the spatial organization of stress granule components. The uncoupling of Mpk1 and Pab1 assembly following enforced nuclear export further raises the possibility that nucleocytoplasmic shuttling of Mpk1 contributes to the normal assembly and maturation of heat-induced stress granules.

### Ola1 is a critical determinant of heat-induced Mpk1 condensation

The extensive colocalization of Mpk1 with Pab1 and Ola1 during heat stress raised the possibility that either protein contributes to the recruitment of Mpk1 into stress granules. Although Mpk1 and Ola1 formed detectable foci before Pab1, the ability of Pab1 to undergo temperature-dependent phase separation independently of other stress granule components suggested that it could contribute to the formation or stabilization of Mpk1-containing assemblies. Pab1 contains four RNA recognition motifs (RRMs) and a proline-rich, low-complexity region (P-domain) whose hydrophobicity modulates the temperature threshold for phase separation (Riback et al., 2017). Substitution of hydrophobic residues within this region increases the temperature required for Pab1 condensation and compromises cellular fitness during prolonged heat stress (Riback et al., 2017). Given the essential nature of PAB1, we examined Mpk1-GFP localization in strains carrying two previously characterized Pab1 variants with impaired temperature-dependent phase separation. The MV→A variant contains substitutions of methionine and valine residues with alanine within the P-domain, whereas the MVFY→AGPNQ variant incorporates additional substitutions targeting aromatic residues (Riback et al., 2017). Following heat shock at 46 °C for 8 min, cells expressing Pab1 MV→A exhibited a significant reduction of approximately 50% in Mpk1 foci density relative to wild type. Surprisingly, the MVFY→AGPNQ variant had no detectable effect on Mpk1 assembly despite its previously characterized defect in temperature-dependent phase separation (Figure 6E). These findings suggest that specific features of the Pab1 low-complexity region influence Mpk1 assembly, although the ability of Pab1 to undergo phase separation alone does not fully account for these effects. Given the similar assembly kinetics of Mpk1 and Ola1 during heat stress, we next examined whether Ola1 contributes to Mpk1 condensation. Remarkably, deletion of OLA1 almost completely abolished heat-induced Mpk1 foci formation, resulting in an approximately 18-fold reduction in foci density relative to wild-type cells (Figure 6F). Together, these findings reveal distinct contributions of Pab1 and Ola1 to Mpk1 assembly. While alterations in the Pab1 low-complexity region differentially influence Mpk1 condensation, Ola1 emerges as a critical determinant of Mpk1 recruitment into heat-induced assemblies.

### Nucleocytoplasmic partitioning of Mpk1 shapes the molecular composition of heat-induced assemblies

Our analysis revealed that mutations affecting Mpk1 domain architecture, catalytic activity and subcellular localization differentially influenced the formation of Mpk1, Pab1 and Ola1 foci. However, quantification of individual foci provides limited insight into how these proteins associate within higher-order assemblies. To establish how the properties of Mpk1 influence the molecular composition of heat-induced assemblies, we performed a comparative analysis across all six Mpk1 variants following heat shock at 46 °C for 8 min (Figure 7A). Spatially connected foci were classified according to the presence of Mpk1, Pab1 and Ola1, allowing us to distinguish seven possible combinations of these proteins (Figure 7B). Analysis of wild-type cells revealed considerable heterogeneity in the composition of heat-induced assemblies. Despite the extensive pairwise colocalization observed between Mpk1, Pab1 and Ola1, only 21% of assemblies contained all three proteins. Interestingly, the largest individual population, representing 41% of all assemblies, contained Mpk1 without detectable Pab1 or Ola1 (Figure 7B). These observations indicate that Mpk1 associates with multiple populations of heat-induced assemblies that differ in their molecular composition. Deletion of the C-terminal disordered region of Mpk1 did not impair the formation of assemblies containing all three proteins. Indeed, assemblies containing all three proteins (hereafter triple positive assemblies) accounted for 31% of those observed in cells expressing the isolated kinase domain. Similarly, despite the reductions in overall Ola1 foci density observed in cells expressing Mpk1-K54R and Mpk1-TAYF, triple positive assemblies accounted for 35% and 26% of assemblies in these strains, respectively (Figure 7B). These findings indicate that the Mpk1 kinase domain is sufficient to support the formation of assemblies containing both Pab1 and Ola1, independently of Mpk1 catalytic activity or activation-loop phosphorylation. The most pronounced changes in assembly composition were observed following manipulation of Mpk1 subcellular localization. Triple positive assemblies represented fewer than 1% of all assemblies in cells expressing either Mpk1-NLS or Mpk1-NES (Figure 7B). Remarkably, despite the increased density of Mpk1 foci observed in Mpk1-NES cells, 66% of assemblies contained Mpk1 alone, while a further 21% contained both Mpk1 and Ola1 without detectable Pab1. Thus, enforced nuclear export of Mpk1 permits the formation of Mpk1–Ola1 assemblies while severely disrupting their association with Pab1. Together, these findings reveal substantial compositional heterogeneity among heat-induced assemblies and identify the nucleocytoplasmic partitioning of Mpk1 as a major determinant of their organization. The ability of cytoplasmically enriched Mpk1 to form abundant foci in the absence of appreciable Pab1 recruitment further suggests that Mpk1 condensation and the assembly of multicomponent stress granules are separable processes.

**Figure 7.**
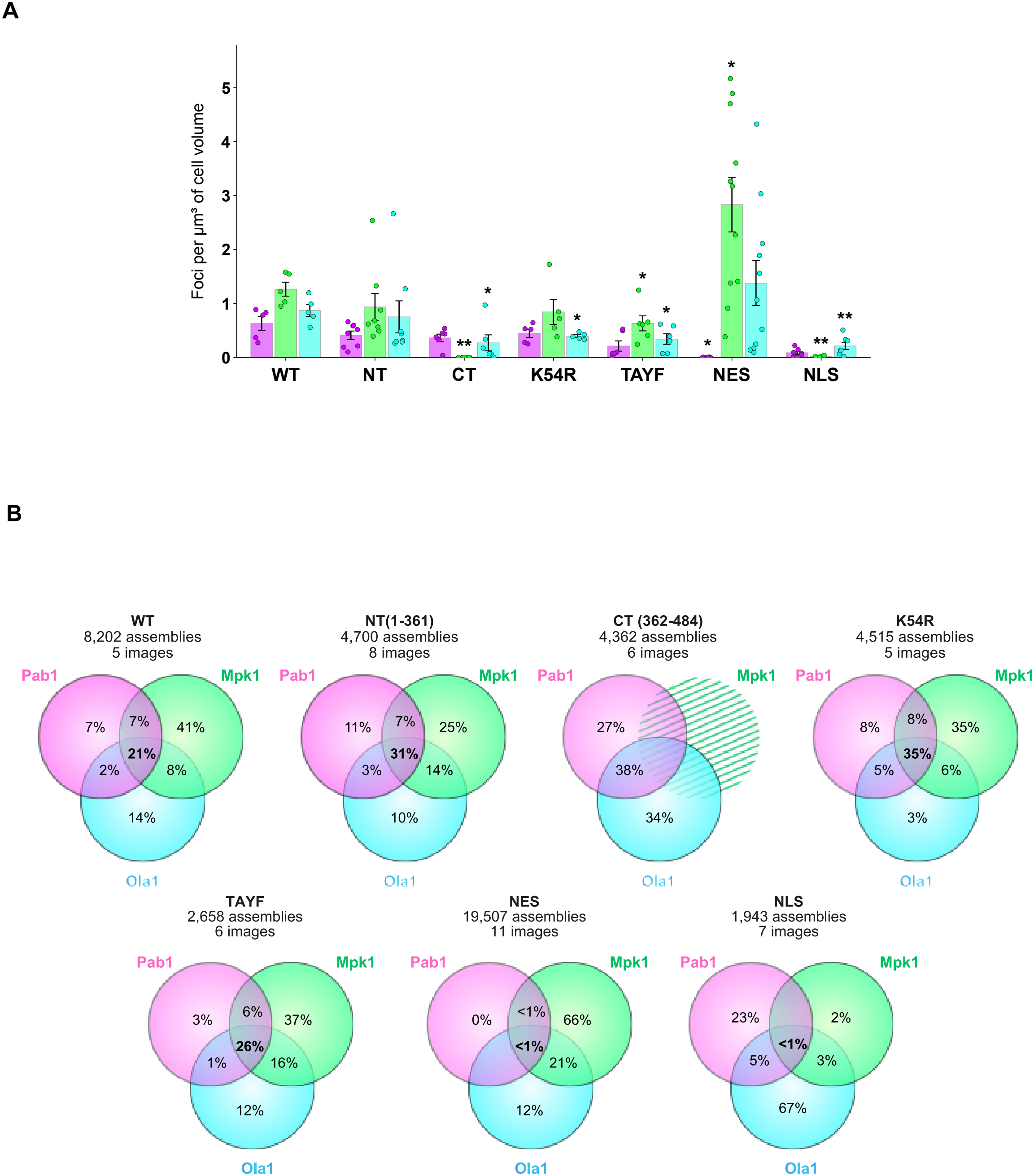
Mpk1 localization alters the composition of heat-induced assemblies. **(A)** Foci densities after 8 min at 46 °C, replotted from Figures 3D, 4C and 6C. Dots represent images. Bars show mean ± SEM. Two-sided Welch’s t-tests versus WT with Holm correction across all six variants per protein. \**p* < 0.05, \*\**p* < 0.01. **(B)** Percentage of assemblies containing each combination of Mpk1, Pab1 and Ola1. Each isolated focus or group of directly or indirectly connected foci counted as one assembly. Bold values indicate assemblies containing all three proteins(triple positive). Hatching indicates no detectable CT foci.

## Discussion

The formation of biomolecular condensates enables cells to rapidly reorganize their proteome and transcriptome in response to environmental change (Glauninger et al., 2025; Harake et al., 2026). Although stress granules have emerged as important regulators of intracellular signaling through the sequestration of signaling proteins, the mechanisms through which stress-activated kinases themselves contribute to granule organization remain poorly understood (Dannenmaier et al., 2021). Here, we identify a previously unrecognized role for the yeast CWI MAP kinase Mpk1 in the assembly and organization of heat-induced stress granules. Mpk1 undergoes extensive redistribution into cytoplasmic foci specifically during heat stress, independently of its catalytic activity and canonical Bck1-mediated activation. Unexpectedly, the N-terminal kinase domain is sufficient for this behavior, despite the presence of a glutamine-rich, intrinsically disordered C-terminal extension. Mpk1 assembly is closely coupled to that of the conserved ATPase Ola1 and precedes the appearance of detectable Pab1-positive granules. Furthermore, manipulating the nucleocytoplasmic distribution of Mpk1 profoundly alters the composition of heat-induced assemblies. Together, these findings expand the established functions of Mpk1 and implicate a stress-activated MAP kinase in the temporal and spatial organization of the cellular heat shock response (Figure 8).

**Figure 8.**
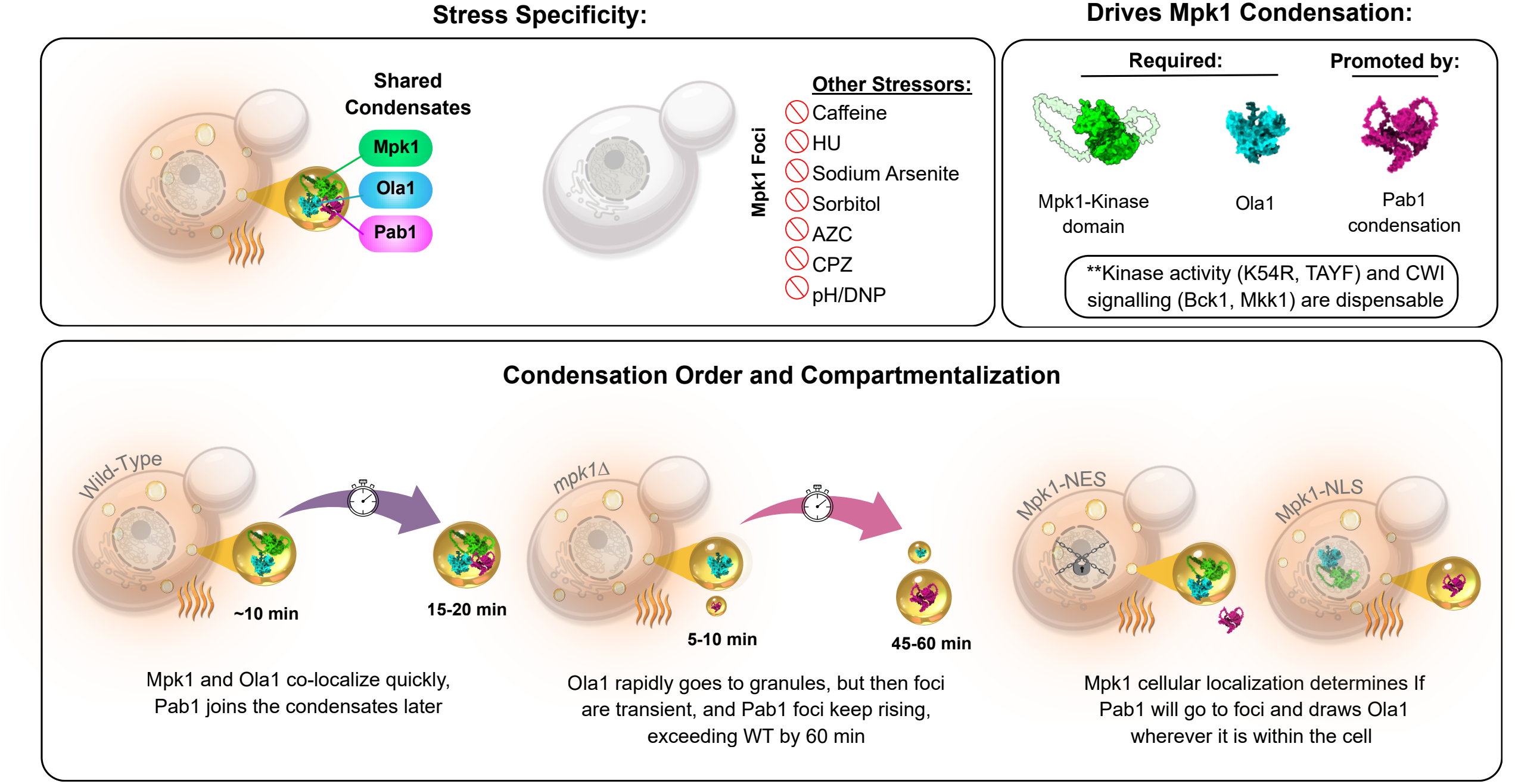
Model for the role of Mpk1 in heat-induced stress granule assembly. The isolated kinase domain is sufficient for heat-induced Mpk1 assembly in cells. Assembly depends strongly on Ola1, varies with Pab1 P-domain substitutions and persists without Mpk1 catalytic activity. At 42 °C, Mpk1 and Ola1 form foci before Pab1. In *mpk1*Δ cells, Ola1 foci decline after an early peak and Pab1 foci exceed wild-type levels by 60 min. Nuclear targeting of Mpk1 coincides with nuclear enrichment of Ola1, whereas enforced nuclear export increases Mpk1 foci density and suppresses Pab1 foci formation.

### Heat-induced Mpk1 condensation is separable from canonical CWI signaling

Mpk1 responds to a diverse range of environmental perturbations, including elevated temperature, cell wall damage, genotoxic stress and membrane perturbation (de Nobel et al., 2000; Kamada et al., 1995; Liu and Levin, 2018; Truman et al., 2009). Despite this diversity of activating stimuli, extensive Mpk1 condensation was observed exclusively following heat shock. The inability of caffeine, hydroxyurea or chlorpromazine to reproduce this response suggests that Mpk1 activation alone is insufficient to promote its recruitment into cytoplasmic assemblies. Furthermore, the persistence of Mpk1 foci following osmotic stabilization suggests that increased mechanical stress on the cell envelope makes a limited contribution to this process. The spatial organization of MAPK signaling pathways is frequently mediated by interactions between successive components of the kinase cascade and associated scaffold proteins. In budding yeast, the scaffold protein Spa2 recruits Mkk1 and Mpk1 to sites of polarized growth, providing a mechanism through which CWI signaling can be spatially restricted (van Drogen and Peter, 2002a). The persistence of heat-induced Mpk1 foci in cells lacking Bck1 or Mkk1 indicates that neither protein provides an obligatory scaffold for Mpk1 assembly. However, the functional redundancy of Mkk1 and Mkk2 leaves open the possibility that these kinases collectively contribute to Mpk1 recruitment. Recent work has revealed an additional level of complexity in the regulation of Mpk1 during heat stress. Liu and Levin (2027) identified a heat-induced CWI signaling complex that transiently recruits the osmoregulatory MAP kinase Hog1 and promotes Mpk1 activation through a mechanism that bypasses MAPKKK-mediated regulation of the upstream MAPKKs. Consequently, the persistence of Mpk1 condensation in bck1Δ cells is compatible with alternative mechanisms of heat-induced Mpk1 regulation. The formation of both signaling complexes and stress-associated condensates in response to elevated temperature raises the possibility that spatial reorganization contributes to the coordination of otherwise distinct MAPK signaling pathways. The relationship between the complex identified by Liu and Levin and the assemblies characterized here remains to be established. Several proteins involved in the yeast heat shock response possess intrinsic temperature-sensitive assembly properties. Pab1 undergoes autonomous temperature- and pH-dependent phase separation, while the condensation threshold of the translation initiation factor Ded1 is adapted to the physiological temperature range of the organism (Iserman et al., 2020; Riback et al., 2017). Similarly, purified Ola1 undergoes a temperature-dependent conformational transition accompanied by assembly between 38 and 42 °C (Dannenmaier et al., 2021). Our observation that chemically induced protein misfolding, membrane perturbation and cytosolic acidification individually fail to reproduce the effects of heat raises the possibility that temperature-dependent changes in Mpk1 or its interacting partners contribute directly to assembly. Such a mechanism would allow elevated temperature to regulate the physical organization of Mpk1 independently of the signaling events responsible for its catalytic activation.

### The Mpk1 kinase domain provides a structural determinant of heat-induced Mpk1 assembly

Intrinsically disordered regions and low-complexity sequences frequently contribute to biomolecular condensation by supporting multivalent interactions between proteins and RNA (Protter et al., 2018; Vandelli et al., 2022; Zhu et al., 2020). The glutamine-rich C-terminal extension of Mpk1 therefore represented a plausible determinant of its recruitment into stress granules. Unexpectedly, this region was dispensable for heat-induced assembly and was unable to form detectable foci in isolation. Instead, the isolated N-terminal kinase domain retained the ability to accumulate in cytoplasmic assemblies containing both Pab1 and Ola1. An emerging body of work has established that structured protein domains can make substantial contributions to environmentally regulated condensation. In Pab1, temperature-dependent partial unfolding of individual RNA recognition motifs exposes interaction surfaces that promote intermolecular association, while the low-complexity region modulates the temperature threshold for assembly (Chen et al., 2024; Riback et al., 2017). These observations provide a precedent for conformational changes within structured domains driving biomolecular assembly. The sufficiency of the Mpk1 kinase domain raises the possibility that the conformational plasticity of protein kinases similarly contributes to their recruitment into stress-induced condensates. The phenotypes of the K54R and TAYF mutants provide further insight into this possibility. Structural studies of ERK2 demonstrated that dual phosphorylation of the conserved TEY motif induces extensive rearrangements of the activation loop and neighboring structural elements, remodeling surfaces involved in substrate recognition and protein docking (Canagarajah et al., 1997; Lee et al., 2004). Although catalytically inactive, Mpk1-K54R retains the capacity for activation-loop phosphorylation, whereas Mpk1-TAYF cannot undergo the corresponding phosphorylation-dependent transition. The approximately 50% reduction in Mpk1-TAYF foci density relative to wild type may therefore reflect an impaired ability to adopt a conformation favorable for intermolecular interactions that support assembly. A precedent for this mechanism exists in the non-catalytic regulation of transcription by Mpk1. Activation-loop phosphorylation promotes the interaction of Mpk1 with Swi4 independently of its catalytic activity, allowing Mpk1-K54R to support FKS2 transcription while Mpk1-TAYF fails to do so (Kim et al., 2008; Truman et al., 2009). The residual assembly of Mpk1-TAYF suggests that activation-loop phosphorylation may enhance the efficiency of condensation without constituting an absolute requirement. The substitutions themselves could also influence the interaction properties of the kinase domain independently of their effects on phosphorylation. Interestingly, both K54R and TAYF reduced Ola1 foci density, suggesting that the recruitment of Mpk1 into condensates and its ability to promote the assembly of associated proteins may have distinct structural and regulatory requirements.

### Molecular chaperones connect Mpk1 conformational regulation with stress granule dynamics

The involvement of the Mpk1 kinase domain in heat-induced assembly is particularly intriguing given its established dependence on the molecular chaperone Hsp90. Mpk1 was among the first yeast MAP kinases identified as an Hsp90 client, with activation-loop phosphorylation promoting its association with Hsp90 and enabling efficient catalytic activation (Millson et al., 2005; Truman et al., 2007). Subsequent work demonstrated that mutations within the Mpk1 activation loop substantially alter Hsp90 binding and differentially affect the catalytic and non-catalytic functions of Mpk1 (Millson et al., 2022). These observations establish the activation loop as an important determinant of both kinase conformation and chaperone engagement. The sensitivity of Mpk1 condensation to activation-loop substitutions raises the possibility that conformational states associated with chaperone recognition also influence the availability of surfaces that mediate condensation. The Hsp70 chaperone system provides an additional connection between CWI signaling and the regulation of stress-induced assemblies. We recently demonstrated that heat stress promotes phosphorylation of the cytoplasmic Hsp70 Ssa1 at T492 through a mechanism involving the cell surface mechanosensor Mid2 and Pkc1 (Omkar et al., 2025). This modification influences the Hsp70 interaction landscape and supports the stability of Bck1, thereby enabling efficient activation of Mpk1. Interestingly, although substitution of Ssa1 T492 with alanine severely impaired Mpk1 activation and delayed the disassembly of Edc3-containing P-bodies during recovery from heat stress, the formation and resolution of Pab1-positive stress granules remained largely unaffected (Omkar et al., 2025). These findings are consistent with the functional separation between canonical CWI signaling and stress granule assembly observed in the present study. Hsp70 also participates directly in the regulation of stress granule dynamics. Reconstitution studies have demonstrated that the yeast Hsp70 Ssa2, together with the J-domain protein Sis1 and the ATP-dependent disaggregase Hsp104, promotes the efficient dispersal of purified Pab1 condensates (Yoo et al., 2022). More recently, Ssa1 and Ssa2 were shown to limit aberrant Pab1 aggregation under unstressed conditions and influence the kinetics of Pab1 granule resolution following heat shock (Buchholz et al., 2025). The ability of molecular chaperones to regulate both signaling kinase conformation and the assembly state of RNA-binding proteins provides a potential mechanism for coordinating these processes during environmental stress. Within this framework, the Hsp70 chaperone code may contribute to the selective regulation of distinct stress-responsive assemblies through modification-dependent changes in client recognition. Whether specific Hsp70 modifications or Hsp90-dependent conformational transitions directly regulate Mpk1 condensation remains unknown.

### Mpk1 and Ola1 exhibit reciprocal control of heat-induced assembly

One of the most striking findings of this study is the near-complete loss of heat-induced Mpk1 foci in cells lacking Ola1. Although Ola1 is an evolutionarily conserved member of the Obg family of ATPases, its contribution to the organization of stress-induced protein assemblies remains incompletely understood. Proteome-wide analyses identified Ola1 among a group of yeast proteins exhibiting particularly rapid and extensive assembly following heat shock (Wallace et al., 2015). Subsequent studies demonstrated that Ola1 possesses intrinsic temperature-sensitive assembly properties and contributes to the recovery of protein synthesis following thermal stress (Dannenmaier et al., 2021). Several observations support a close functional relationship between Mpk1 and Ola1. Both proteins formed detectable foci within the first 10 min of exposure to 42 °C, preceding the appearance of Pab1-positive granules. Mutations that impaired Mpk1 assembly also influenced Ola1 foci formation, while nuclear targeting of Mpk1 was accompanied by nuclear enrichment of Ola1. Furthermore, deletion of MPK1 altered the persistence of Ola1 assemblies without preventing their initial formation. These findings reveal an asymmetry in the relationship between the two proteins. Ola1 is required for efficient Mpk1 recruitment, whereas Mpk1 contributes primarily to the maintenance and spatial organization of Ola1 assemblies. The recent demonstration that Ola1 physically interacts with the MAP kinase Pmk1 and its upstream kinase Pek1 in Schizosaccharomyces pombe provides an intriguing evolutionary context for these observations (Luo et al., 2025). In fission yeast, Ola1 negatively regulates Pmk1 signaling and limits the accumulation of mitochondrial reactive oxygen species (Luo et al., 2025). The functional relationship between Ola1 and Mpk1 identified here raises the possibility that an association between Obg-family ATPases and cell integrity MAP kinases is conserved across divergent fungal species. In budding yeast, such an association could contribute to the spatial redistribution of the kinase during heat stress, although the extent to which this relationship involves direct physical interactions remains unresolved. The sensitivity of both Mpk1 and Ola1 assemblies to cycloheximide further suggests that their accumulation is influenced by the availability of non-translating mRNAs. Previous work demonstrated that cycloheximide suppresses the formation of microscopically detectable Pab1 granules while permitting the persistence of Ola1 foci under acute heat stress (Wallace et al., 2015). The greater sensitivity of Ola1 assembly to cycloheximide observed here may reflect differences in strain background, fluorescent tagging, treatment conditions or the detection of assemblies of different sizes. These observations also highlight the importance of distinguishing the initial self-association of individual proteins from their subsequent incorporation into larger, microscopically detectable ribonucleoprotein assemblies.

### Mpk1 and Ola1 contribute to an early stage of stress granule organization

The temporal separation between Mpk1–Ola1 assembly and the appearance of Pab1-positive granules provides insight into the order of molecular events underlying stress granule formation. Previous studies have demonstrated that stress granule components can assemble sequentially in response to increasing thermal stress. In budding yeast, the translation elongation factor eEF3 forms assemblies at 42 °C that subsequently serve as sites of accumulation of eIF3-containing stress granules following exposure to 46 °C (Grousl et al., 2013). More recently, transcriptome-wide analyses demonstrated that extensive mRNP condensation can precede the appearance of microscopically detectable stress granules, revealing an additional level of organization during the early stages of the stress response (Glauninger et al., 2025). Our observations are consistent with a model in which Mpk1 and Ola1 participate in an early phase of heat-induced assembly that precedes detectable Pab1 accumulation. However, deletion of MPK1 did not prevent the initial appearance of either Ola1 or Pab1 foci. Indeed, Pab1 foci appeared earlier in *mpk1*Δ cells and eventually accumulated to levels exceeding those observed in wild-type cells. The altered kinetics of Pab1 assembly, together with the reduced persistence of Ola1 foci, suggest that Mpk1 contributes to the coordination of granule assembly and maturation. An additional possibility is that Mpk1 regulates the balance between assembly and disassembly, thereby influencing the lifetime of distinct populations of stress-induced condensates. The effects of mutations within the low-complexity P-domain of Pab1 further illustrate the complexity of these interactions. Both the MV→A and MVFY→AGPNQ substitutions increase the temperature threshold for Pab1 phase separation (Riback et al., 2017), yet only MV→A substantially reduced Mpk1 foci density. This differential response suggests that the contribution of Pab1 to Mpk1 assembly cannot be explained solely by its intrinsic propensity to phase separate. Changes in P-domain composition may alter interactions with other granule components or influence the organization of Pab1-containing assemblies independently of their effects on bulk phase behavior. The persistence of Mpk1 foci in both mutant backgrounds is also consistent with the ability of Mpk1 to assemble before the appearance of detectable Pab1-positive granules.

### Nucleocytoplasmic partitioning of Mpk1 influences stress granule composition

Stress granules are compositionally heterogeneous assemblies whose molecular constituents vary with the nature, intensity and duration of stress. Recent biochemical characterization of stress granule cores isolated from yeast and human cells has further demonstrated substantial heterogeneity in their protein and RNA composition (Demeshkina and Ferré-D’Amaré, 2025). Our analysis extends these observations by identifying distinct populations of heat-induced assemblies containing different combinations of Mpk1, Ola1 and Pab1. Despite the extensive overlap between Mpk1 and both stress granule markers, only approximately one-fifth of spatially connected assemblies in wild-type cells contained all three proteins. Furthermore, Mpk1-containing assemblies lacking detectable Pab1 and Ola1 represented the largest individual population. This heterogeneity may reflect differences in assembly kinetics, maturation state or molecular function. It also raises the possibility that Mpk1 partitions between multiple classes of heat-induced assemblies, only a subset of which mature into conventional Pab1-positive stress granules. The preservation of triple positive assemblies in cells expressing the isolated kinase domain and catalytically inactive Mpk1 variants indicates that Mpk1 catalytic activity is dispensable for the spatial association of these three proteins. In contrast, altering the nucleocytoplasmic distribution of Mpk1 profoundly disrupted their co-assembly. Nuclear targeting of Mpk1 suppressed its condensation and promoted nuclear enrichment of Ola1, whereas enforced nuclear export enhanced Mpk1 condensation while almost completely abolishing Pab1 foci formation. The latter phenotype is particularly informative because it uncouples the accumulation of Mpk1-containing assemblies from the appearance of a canonical stress granule marker. Mpk1 has well-established functions in regulating the nucleocytoplasmic distribution of transcriptional regulators and the nuclear retention of non-heat-shock mRNAs during thermal stress (Carmody et al., 2010; Kim et al., 2010). Consequently, alterations in Mpk1 localization could influence stress granule assembly through changes in the availability or composition of cytoplasmic mRNPs. Alternatively, increasing the cytoplasmic concentration of Mpk1 may favor the formation of assemblies that sequester factors required for Pab1 recruitment. The persistence of Ola1-containing assemblies in Mpk1-NES cells supports the existence of distinct molecular requirements for the accumulation of individual stress granule components. Collectively, these findings suggest that the subcellular distribution of a signaling kinase can influence both the abundance and composition of stress-induced assemblies.

### Implications for the coordination of stress signaling and proteostasis

The recruitment of signaling proteins into stress granules provides a mechanism for rapidly altering cellular signaling during periods of environmental stress. In budding yeast, sequestration of TORC1 into stress granules delays its reactivation during recovery from heat shock (Takahara and Maeda, 2012). In mammalian cells, DYRK3 coordinates stress granule dissolution with mTORC1 signaling, while sequestration of the scaffold protein RACK1 suppresses stress-activated MAPK signaling and apoptosis (Arimoto et al., 2008; Wippich et al., 2013). These examples illustrate how the physical redistribution of signaling components can influence the duration and magnitude of cellular stress responses. The recruitment of Mpk1 into heat-induced assemblies could similarly regulate its accessibility to substrates, phosphatases, molecular chaperones and other interacting proteins. Local concentration of Mpk1 within condensates could favor interactions with a subset of binding partners, while reducing its availability for other cellular functions. The reciprocal relationship between Mpk1 and Ola1 further raises the possibility that the spatial organization of Mpk1 contributes to the coordination of cell integrity signaling with translational recovery. Given the established role of Ola1 in promoting protein synthesis following heat stress (Dannenmaier et al., 2021), the ability of Mpk1 to influence the persistence and composition of Ola1-containing assemblies may have consequences for the restoration of proteostasis during recovery. Several aspects of this model remain unresolved. The appearance of microscopically detectable foci establishes the spatial redistribution of Mpk1 but does not define the material properties of these assemblies or the extent to which Mpk1 undergoes autonomous condensation. Similarly, the temporal and genetic relationships between Mpk1, Ola1 and Pab1 support a model of coordinated assembly without establishing a direct sequence of molecular recruitment events. These distinctions are particularly relevant given the compositional heterogeneity of the assemblies identified here. Together, our findings reveal a previously unrecognized role for a stress-activated MAP kinase in the spatial organization of the cellular heat shock response. The ability of the Mpk1 kinase domain to support heat-induced assembly independently of its catalytic activity expands the functional repertoire of conserved protein kinase domains. Furthermore, the reciprocal relationship between Mpk1 and Ola1, coupled with the profound effects of Mpk1 localization on stress granule composition, suggests that signaling kinases can actively shape the assemblies into which they partition. These findings raise the possibility that regulated kinase condensation represents a more widespread mechanism through which cells coordinate signal transduction with the dynamic reorganization of the proteome during environmental stress.

## Materials and Methods

### Reagents and resources

Details on all reagents, primers and resources (yeast strains and plasmids) are provided in Supplementary Table 1.

### Yeast Strains and growth conditions

Yeast cultures were grown in either YPD (1% yeast extract, 2% glucose, 2% peptone) or grown in SD (0.67% yeast nitrogen base without amino acids and carbohydrates, 2% glucose) supplemented with the appropriate nutrients to select for plasmids and tagged genes. Escherichia coli DH5α was used to propagate all plasmids. E. coli cells were cultured in Luria broth medium (1% Bacto tryptone, 0.5% Bacto yeast extract, 1% NaCl) and transformed to ampicillin or kanamycin resistance by standard methods. For epitope tagging the genomic copy of Ola1 with a BFP2 epitope tag at the carboxy terminus, the pFA6a-BFP2-Kan plasmid was used. For epitope tagging the genomic copy of Pab1 with the mKate2 epitope tag at the carboxy terminus, the pFA6a-mKate2-Ura3 plasmid was used. Primer sequences are available in Supplementary Table 1. Genotypes were confirmed by PCR analysis.

To induce the heat shock response, cells were incubated in 50mL of -His SD media at 25°C overnight to reach mid-log phase. Cells were then centrifuged at 3000g for 2 min, resuspended in media preheated to 46°C, and placed in an Eppendorf® SmartBlock Thermoblock for 8 min at 46°C. Cells were imaged using the Leica Stellaris 8 confocal microscope.

### Plasmid construction

Plasmids for the expression of FLAG-Mpk1-eGFP were created by Genscript. Full sequences of these plasmids are available in Supplementary Table 1.

### Disorder Prediction

Intrinsic disorder and binding predictions were made by importing UniProt accession code Q00772 into AIUPred-disorder and selecting for no smoothing (Erdős et al., 2025; Erdős and Dosztányi, 2024; The UniProt Consortium, 2017).

### Protein visualization

The AlphaFold-predicted structures of Mpk1 (AF-Q00772-F1), Ola1 (AF-P38219-F1), and Pab1 (AF-P04147-F1) were rendered using ChimeraX software (Jumper et al., 2021; Meng et al., 2023).

### Fluorescent Imaging

Yeast cells from cultures grown to log phase (OD600 ≈ 0.6) and treated with the indicated stressor were mounted in selective growth medium (SC-His) on Fisherbrand™ ColorFrost™ Disposable Microscope Slides.

Images were acquired with a Leica 63x/1.40 oil HC Plan Apochromat CS2 objective on a Leica Stellaris 8 point-scanning confocal microscope equipped with white light laser for excitation and spectrally adjustable HyD S detectors. Ola1-BFP2, Mpk1-GFP, and Pab1-mKate2 images were collected sequentially, between lines, with the following excitation and emission settings: Ola1-BFP2 (excitation 405 nm, emission 420 nm – 485 nm), Mpk1-GFP (excitation 496 nm, emission 505 nm – 579 nm), Pab1-mKate2 (excitation 587 nm, emission 600 nm – 712 nm). Acquisition settings were 1024×1024 pixels with a 3.5× zoom to achieve a pixel size of 52 nm and a scanning speed of 400 Hz. The pinhole size was set to 1.2 AU to optimize signal-to-noise ratio and resolution. Leica Lightning adaptive deconvolution was applied post-acquisition.

For heat-shocked experiments, cells were imaged in a Tokai Hit stagetop incubator to maintain heat stress conditions

### Imaris image analysis and foci quantitation

We analyzed three-dimensional confocal image stacks in Imaris 11.0 (Oxford Instruments) after Lightning adaptive deconvolution. We segmented individual cells as surfaces and used the cell surfaces to define the regions of interest for independent segmentation of Mpk1-GFP, Pab1-mKate2 and Ola1-BFP2 foci. We selected segmentation parameters (estimated diameter, background subtraction and intensity and quality thresholds) using representative images and applied the same settings throughout each experiment. We checked segmentation against the original fluorescence images and excluded cells with incomplete boundaries, severe saturation, substantial movement or insufficient signal. We quantified cells and foci using the per-object Imaris Detailed export (Surface_OnePageMultiComponent_Detailed.csv). We used the Average and Overall exports only to verify the results and treated blank entries in the “Number of Disconnected Components” field as zero. Each segmented cell had a unique integer label from 1 to the number of cells in the image. We identified the channel containing these labels in each image (channel 5 for three-color images and channel 3 for GFP-only images). We assigned each focus to the cell whose label matched the value at the intensity center of the focus, rounded to the nearest integer. We excluded foci with a label of zero or no matching cell. To verify label assignment, we compared the label at each cell’s intensity center with its assigned identifier and manually reviewed images in which 50% or fewer of the labels matched. For images lacking cell labels, we identified cells whose surfaces touched or overlapped each focus (minimum surface-to-surface distance ≤ 0 µm) and assigned the focus to the candidate cell with the nearest center. We recorded zero foci for an acquired channel with no detected surfaces and excluded channels that were not acquired. For each image and fluorescence channel, we calculated foci density by dividing the number of foci assigned to cells by the summed volume of the segmented cells (foci per µm³ of cell volume). We also calculated the number of foci per cell, the percentage of cells containing at least one focus, mean focus volume and total foci volume per unit cell volume.

### Pairwise colocalization and assembly composition

For each ordered pair of proteins, we scored a focus of the first protein as colocalized if it touched or overlapped at least one focus of the second protein (minimum surface-to-surface distance ≤ 0 µm). We pooled counts across images for each condition and divided the number of colocalized foci of the first protein by the total number of foci of that protein. Thus, the percentage of Mpk1 foci contacting Pab1 could differ from the percentage of Pab1 foci contacting Mpk1. In the dot plots, color indicates this percentage and dot size indicates the foci density of the first protein. For Figure 7B, we linked foci in different fluorescence channels when their surfaces touched or overlapped, using the distance between focus centers to select the nearest partner. We counted each group of directly or indirectly linked foci as one assembly and each isolated focus as a separate assembly. We classified assemblies by the combination of proteins present and calculated the percentage in each category for each strain.

### Statistical analysis

For hypothesis testing, each image contributed one value per measured outcome and channel. We report image-level means ± standard error of the mean (SEM). Where sample sizes are given as images (cells), the number in parentheses is the total number of cells analyzed. Per-cell measurements were descriptive and did not enter the statistical tests. We summarized the 42 °C time courses descriptively (Figure 5C,D).

We compared groups using two-sided Welch’s t-tests (scipy.stats.ttest_ind, equal_var=False) (Welch, 1947). We applied the Holm correction separately for each protein and outcome within each family of comparisons (Holm, 1979). Single planned comparisons were unadjusted. We used a significance threshold of p < 0.05 (*p < 0.05, **p < 0.01, ***p < 0.001). The same nine untreated wild-type (WT) images at 25 °C served as controls in Figures 1D, 2D, 3D, 4C, 5C and 6C, and the same five wild-type images acquired after 8 min at 46 °C served as the heat-shock reference in Figures 1D, 2D, 3D, 4C, 6C and 7A. The same seven BY4741 images acquired after 8 min at 46 °C served as the control in Figures 4F and 6F. Foci densities for the Mpk1 variants at 46 °C are reported in Figures 3D, 4C and 6C and replotted in Figure 7A

In Figure 1D, we compared caffeine, hydroxyurea, sodium arsenite and sorbitol with the untreated control at 25 °C and adjusted across the four comparisons. We separately compared heat shock with and without sorbitol. In Figure 2D, we adjusted across seven comparisons with the untreated pH 6 control at 25 °C (AZC, CPZ, pH 5 or 8 without DNP and pH 5, 6 or 8 with DNP). At 46 °C, we compared each Mpk1 variant with WT and adjusted across the two variants in each panel (Figures 3D, 4C and 6C). Figure 7A combines the same data and adjusts across all six variants per protein. The unadjusted p values are identical, but the adjusted values can differ. In Figure 4F, we compared *bck1*Δ and *mkk1*Δ with BY4741 WT and adjusted across the two strains separately for foci density, mean focus volume and total foci volume per unit cell volume. We adjusted across the two Pab1 variants compared with Pab1 WT (Figure 6E) and tested *ola1*Δ against BY4741 WT as a single comparison (Figure 6F). For strains imaged only in the GFP channel, we also performed Mann–Whitney U tests as a sensitivity analysis (Holm, 1979; Mann and Whitney, 1947; Welch, 1947). Both tests yielded the same conclusions for foci density. We analyzed the data in Python 3 using pandas, NumPy and SciPy and generated plots using Matplotlib or GraphPad Prism (Harris et al., 2020; Hunter, 2007; McKinney, 2010; Virtanen et al., 2020).

## Author and Affiliation Details

### Author details

**Megan M Mitchem** Department of Biological Sciences, The University of North Carolina at Charlotte, Charlotte, NC 28223

**Contribution** Conceptualization, Data curation, Formal analysis, Funding acquisition, Investigation, Methodology, Resources, Software, Supervision, Validation, Visualization, Writing - original draft

**Emma Light-Gregory** Department of Biological Sciences, The University of North Carolina at Charlotte, Charlotte, NC 28223

**Contribution** Conceptualization, Data curation, Formal analysis, Methodology, Resources, Software, Validation, Visualization, Writing - original draft

**Jessica Shivas** Charlotte Advanced Light Microscopy Facility, The University of North Carolina at Charlotte, Charlotte, NC 28223

**Contribution** Resources, Validation, Investigation, Methodology, Writing - original draft,

**Andrew W Truman** Department of Biological Sciences, The University of North Carolina at Charlotte, Charlotte, NC 28223

**Contribution** Conceptualization, Resources, Supervision, Funding acquisition, Validation, Investigation, Methodology, Writing - original draft, Project administration

## Data Availability

All data generated or analyzed during this study are included in the manuscript and supporting files.

## Acknowledgements

We thank Dr. D. Allan Drummond (University of Chicago) for the Pab1 strains used in this study.

## Abbreviations

Mpk1: Mitogen activated kinase 1
HSP: Heat Shock Protein
IP: immunoprecipitation
Pkc1: Protein Kinase C 1
Bck1: Bypass of C Kinase 1
Mkk1: Mitogen-activated protein Kinase-Kinase 1
Pab1: Poly(A) Binding protein 1
Ola1: Obg-Like ATPase 1

---

**Figure 1—source data 1.** Sample sizes, foci densities and pairwise overlap for the stress and sorbitol treatments **(D, E)**.

**Figure 2—source data 1.** Sample sizes, foci densities and pairwise overlap for chemical and pH treatments **(D, E)**.

**Figure 3—source data 1.** Foci densities and pairwise overlap for full-length Mpk1 and the NT and CT fragments **(D, E)**.

**Figure 4—source data 1.** Foci densities **(C, F)** and pairwise overlap **(D)** for Mpk1 variants and deletion strains.

**Figure 5—source data 1.** Sample sizes, mean foci densities and SEM **(C, D)** and pairwise overlap **(E, F)** at each time point.

**Figure 6—source data 1.** Foci densities (C, E, F) and pairwise overlap **(D)** for localization variants, Pab1 mutants and *ola1*Δ cells.

**Figure 7—source data 1.** Per-image foci densities **(A)** and assembly counts by marker combination **(B)**.

**Figure 5—figure supplement 1.**
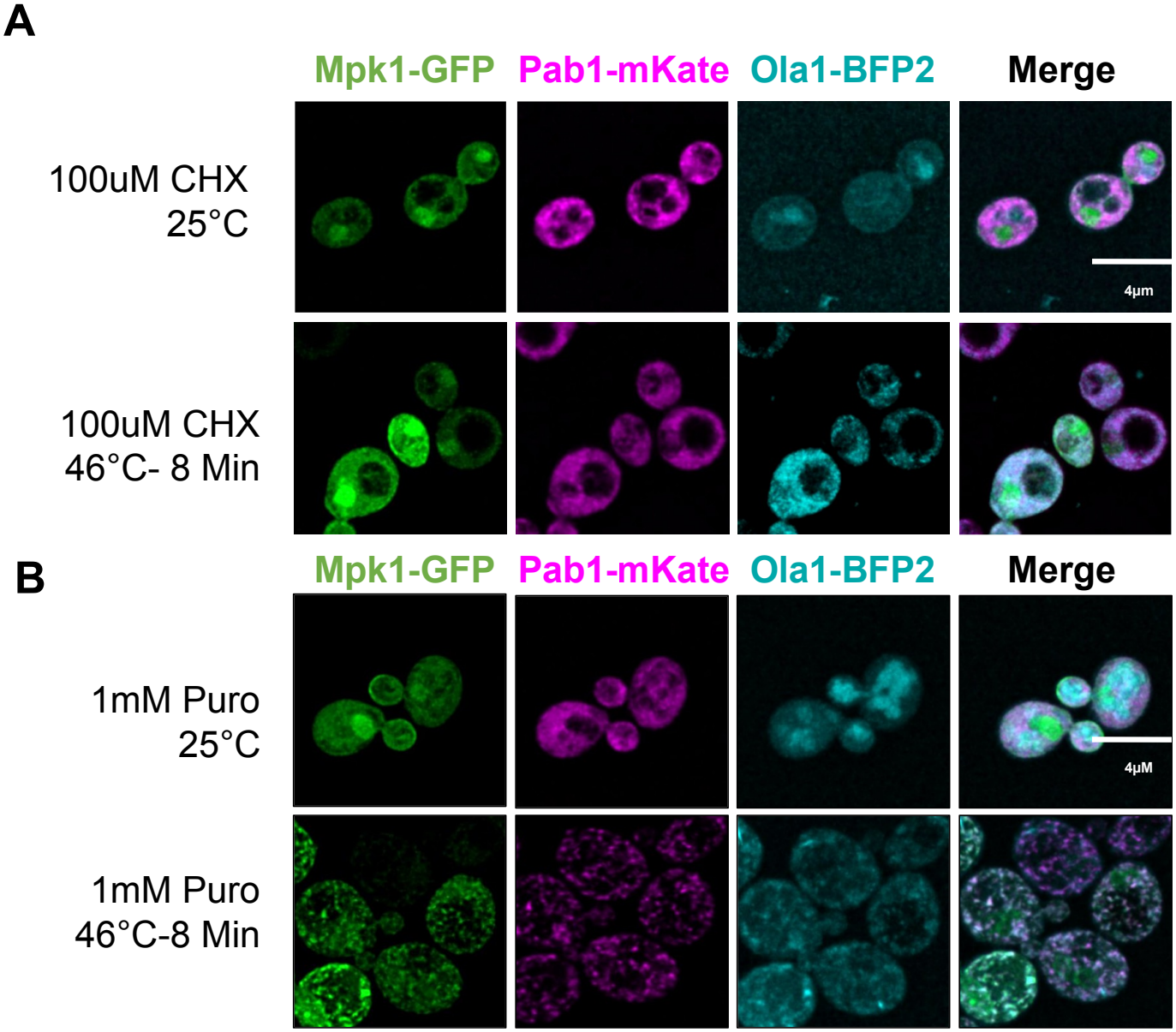
Cycloheximide suppresses heat-induced Mpk1, Pab1 and Ola1 foci. Cells were pretreated for 30 min with **(A)** 100 µM cycloheximide or **(B)** 1 mM puromycin and imaged at 25 °C or after 8 min at 46 °C. Scale bars, 4 µm.

