## Supplemental Source files for "The stress-activated MAP kinase Mpk1 regulates the assembly and composition of heat-induced stress granules": README.md

# Mitchem et al. - source data and statistics

Figure numbering follows the 12-12-26 figure set.

## What is here

`MANIFEST.csv` lists every quantified panel with the plot file and the data files behind it.

One folder per figure that contains quantification. Each holds:

- `per-image foci.csv` - one row per image per protein: number of cells, foci counted,
  total cell volume, foci per um^3 of cell volume, foci per cell, and the percentage of
  cells containing at least one focus. These per-image values are the units the statistics
  are run on.
- `per-image colocalization.csv` - one row per image per ordered protein pair: the number
  of foci of the first protein, how many of those touch or overlap a focus of the second,
  and the percentage. Colocalization counts a pair only where the Imaris surface-to-surface
  shortest distance is <= 0 um (touching or overlapping). Imaris Coloc+/- classes are not used.
- the statistics tables behind that figure's asterisks.
- the plotted panel itself, as a PNG and an editable SVG, named for the panel it is
  (for example `Figure 3D and 3E.png`). These are the graphs as drawn from the data in
  the same folder, in Python with Matplotlib. The puncta-per-cell plots beside the images
  were drawn in GraphPad Prism from `dots per cell by strain.xlsx` and are not included as
  files; the confocal image panels are not included either.

`dots per cell by strain.xlsx` - the source data for the puncta-per-cell plots shown beside the
images in Figures 1A-C, 2A-C, 3B-C, 4A-B and 6A-B, which were drawn in GraphPad Prism. 57 tabs, one per strain/treatment, one row per cell, columns in
the order Ola1-BFP, Pab1-mKate, Mpk1-GFP, as raw dot counts and per um^3 of that cell's
volume. Each tab ends with Mean and SEM across cells. The Index tab lists every group with
its image and cell counts and the mean +/- SEM for all three proteins.

`Additional analyses/` - analyses that support the text rather than a specific panel:
exact statistics for every significant finding, the focus-count vs focus-size vs
total-foci-volume comparison for every experiment, and per-experiment-date means and tests.

## Figure map

| Folder | Panels |
|---|---|
| Figure 1 - heat and other stressors | 1D, 1E |
| Figure 2 - misfolding, membrane and pH | 2D, 2E |
| Figure 3 - Mpk1 truncations | 3D, 3E |
| Figure 4 - kinase activity and CWI | 4C, 4D, 4F |
| Figure 5 - 42C time course | 5C, 5D, 5E, 5F |
| Figure 5 - supplement 1 - translation inhibitors | quantification reported in the legend |
| Figure 6 - compartmentalization | 6C, 6D, 6E, 6F |
| Figure 7 - summary and assemblies | 7A, 7B |

Every value in the figure legends was recomputed from the per-image files in this archive and
matches. The seven strains at 46 C appear in both their own figure folder and in Figure 7, and
the two sets of values are identical, not merely consistent.

Figure 8 contains no quantification. Figure 5-figure supplement 1 shows images only, but its
conditions are quantified and the values are reported in its legend.

## Analysis summary

Imaris surfaces were generated for the cells and for the Mpk1-GFP, Pab1-mKate and Ola1-BFP2
foci. The cell label image is Channel 5 in the three-color experiments and Channel 3 in the
Mpk1-GFP-only experiments. The cell surface is the region of interest, so every exported focus is
already inside a cell; no further distance filter is applied.

Foci are reported per um^3 of total cell volume in the image, which controls for differences
in cell number and cell size between images. A channel that was imaged and contained no foci
counts as zero. A channel that was not imaged is excluded, and appears as a blank cell rather
than a zero.

Assemblies (Figure 7B) are connected components: foci of different channels are linked when
their Imaris shortest surface-to-surface distance is <= 0 um, with the nearest partner chosen
by center position. Each assembly is then classified by which proteins it contains.

Where the Number of Disconnected Components field is blank in an export, it is read as 0.

## Statistics

The image is the unit of replication for every test. Sample sizes are images, with cell counts
given in parentheses in the legends, and error bars are SEM across images. Per-cell values were not used
for hypothesis testing, but they are the source data for the puncta-per-cell plots beside the
image panels.

All comparisons used Welch's unequal-variance two-sided t-test on per-image foci per um^3
(scipy.stats.ttest_ind, equal_var=False), alpha = 0.05, with Holm-Bonferroni step-down
correction applied separately for each protein within the family below.

| Figure | Family |
|---|---|
| 1D | 46 C vs 25 C alone; caffeine, HU, arsenite, sorbitol each vs 25 C, corrected over 4; 46 C + sorbitol vs 46 C alone |
| 2D | 46 C vs 25 C (pH 6) alone; AZC, CPZ, pH 5, pH 8, pH 5+DNP, pH 6+DNP, pH 8+DNP each vs 25 C, corrected over 7 |
| 3D | NT, CT vs WT at 46 C, corrected over 2 |
| 4C | K54R, TAYF vs WT at 46 C, corrected over 2 |
| 4F | bck1 delta, mkk1 delta vs BY WT, corrected over 2, separately for foci per um^3, mean focus volume and total foci volume |
| 5C, 5D | no tests; mean of images +/- SEM |
| 6C | NES, NLS vs WT at 46 C, corrected over 2 |
| 6E | Pab1 MV->A, Pab1 MVFY->AGPNQ vs Pab1 WT, corrected over 2 |
| 6F | ola1 delta vs BY WT, single test, no correction |
| 7A | six mutant strains vs WT at 46 C, corrected over 6 |
| 5-fig supp 1 | 46 C + CHX vs 46 C, 25 C + CHX vs 25 C, 25 C + puromycin vs 25 C, corrected over 3 |

Because the Figure 7A family is larger than those in Figures 3, 4 and 6, adjusted p-values for
the same comparison differ between those figures and Figure 7A; the unadjusted p-values are
identical. For the Mpk1-GFP-only comparisons the Mann-Whitney U test was run alongside Welch's
test as a distribution-free check; both values are in the statistics tables.

Asterisks: * p < 0.05, ** p < 0.01, *** p < 0.001. Exact p-values are in the statistics
tables, the figure legends and the main text.

## Groups processed separately

Sodium arsenite, pH 8 and K54R 25 C were quantified in separate runs from the main batch, and the
Mpk1-GFP-only strains (BY WT, bck1 delta, mkk1 delta, ola1 delta, Pab1 WT, Pab1 MV->A,
Pab1 MVFY->AGPNQ) were imaged in the GFP channel only. Per-cell values for all of these were
rebuilt from the raw Imaris exports and checked against the per-image values used in the figures.

Two details of those exports matter for anyone recomputing them. The cell label image is
Channel 5 in the three-color experiments but Channel 3 in the Mpk1-GFP-only experiments, which
have only three channels; the label channel is detected per image as the one whose cell values
form a 1..n set. Label 0 means unassigned, not cell number 0, so foci and cells carrying it are
excluded. Where an image has no label channel, foci are assigned to the nearest cell center
among those whose shortest distance to the cell surface is <= 0 um. Rebuilt this way, every
image reproduces the per-image foci count used in the figures exactly.

The unstressed tabs for the Mpk1-GFP-only strains correspond to the unstressed image panels in
Figures 4F, 6E and 6F. Those panels are shown but are not quantified in the figures, so these
tabs have no matching statistics table.

Conditions and strains not shown in the figures are not included.

## Notes

- Imaging files labeled 39 C are 42 C; the 39 C spot-assay plates are genuine.
- All caffeine experiments are 90 min.
- 25 C is the unstressed condition (pH 6). The pH 6 data in Figure 2 are the same images
  as the 25 C data used elsewhere.
- Mpk1-GFP is plasmid-borne in a host with MPK1 deleted; Pab1-mKate and Ola1-BFP2 are
  endogenously tagged.
- In `dots per cell by strain.xlsx`, SEM is across cells. The figures use SEM across images,
  so the two will not match.
