## Supplementary figures and images for "The stress-activated MAP kinase Mpk1 regulates the assembly and composition of heat-induced stress granules"

### Figure 1D and 1E.png

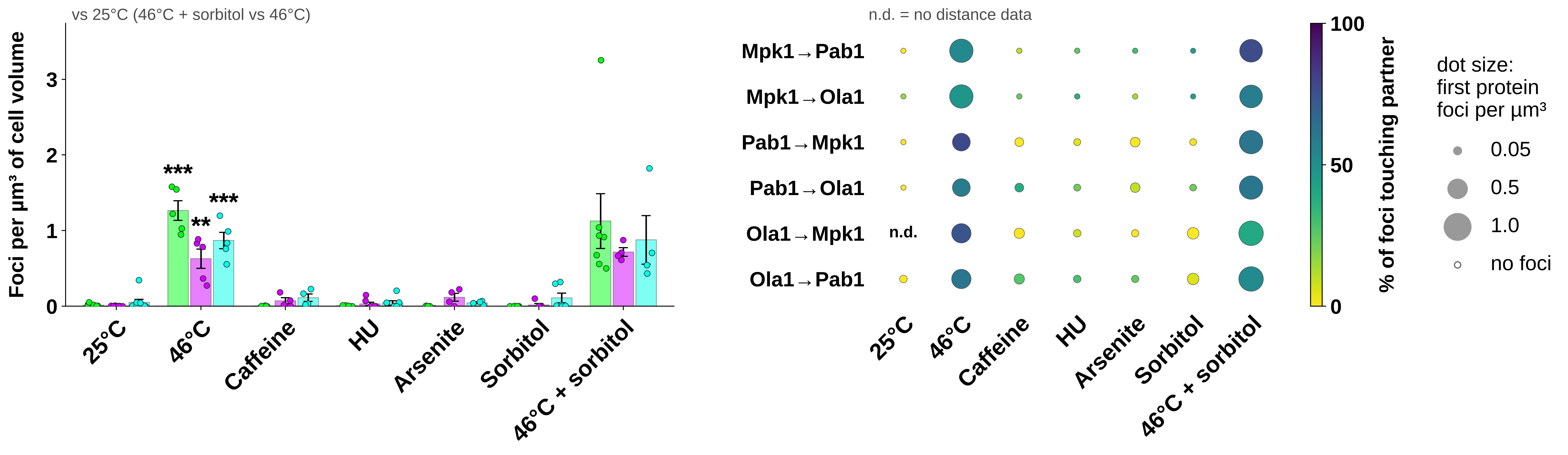

### Figure 2D and 2E.png

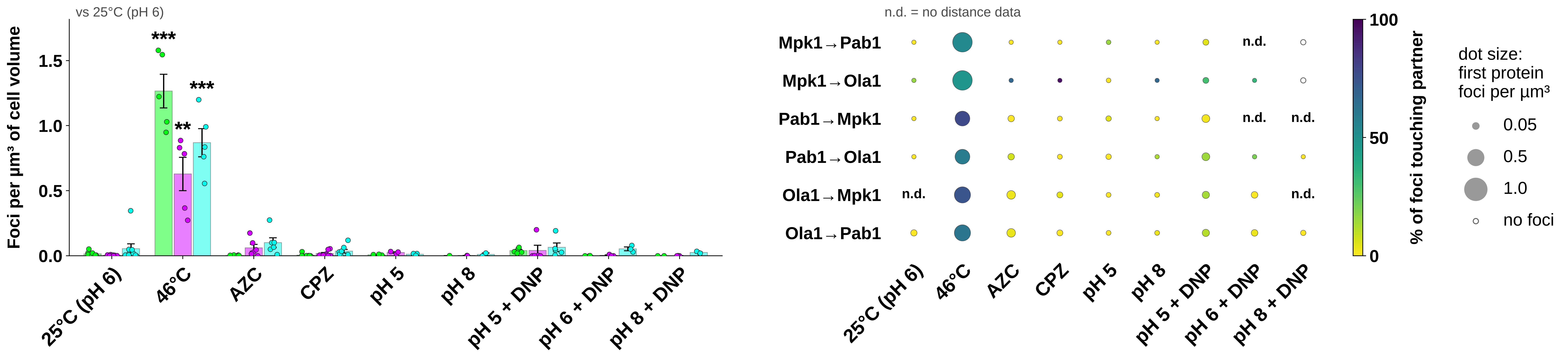

### Figure 3D and 3E.png

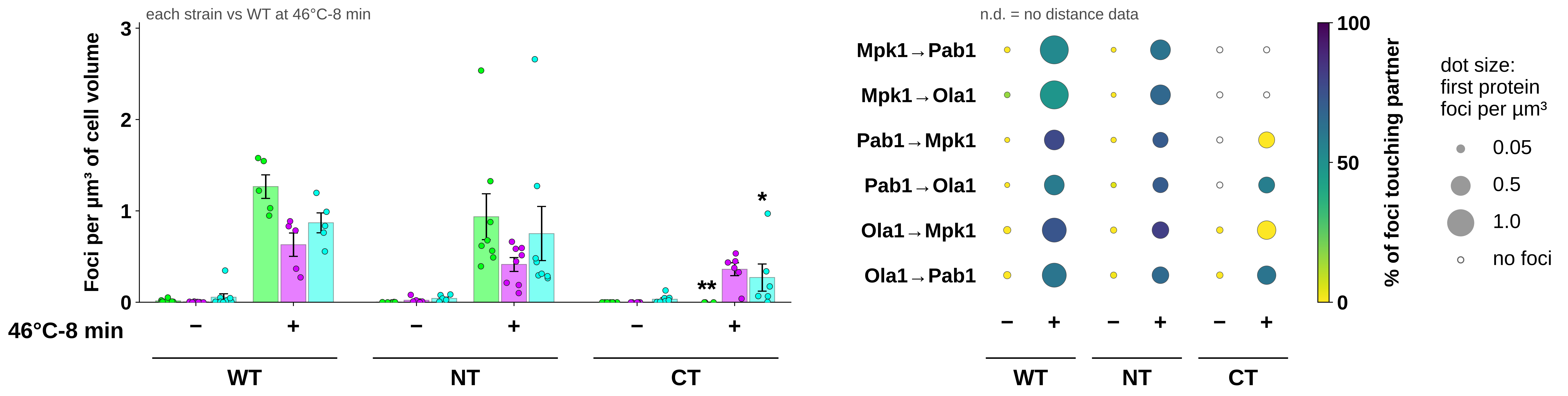

### Figure 4C and 4D.png

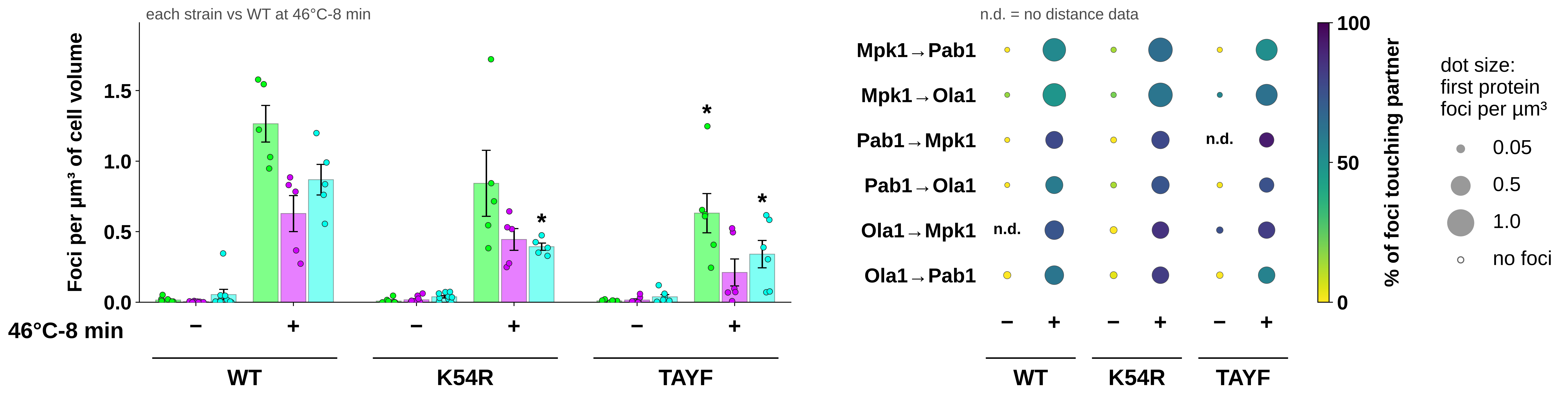

### Figure 4F.png

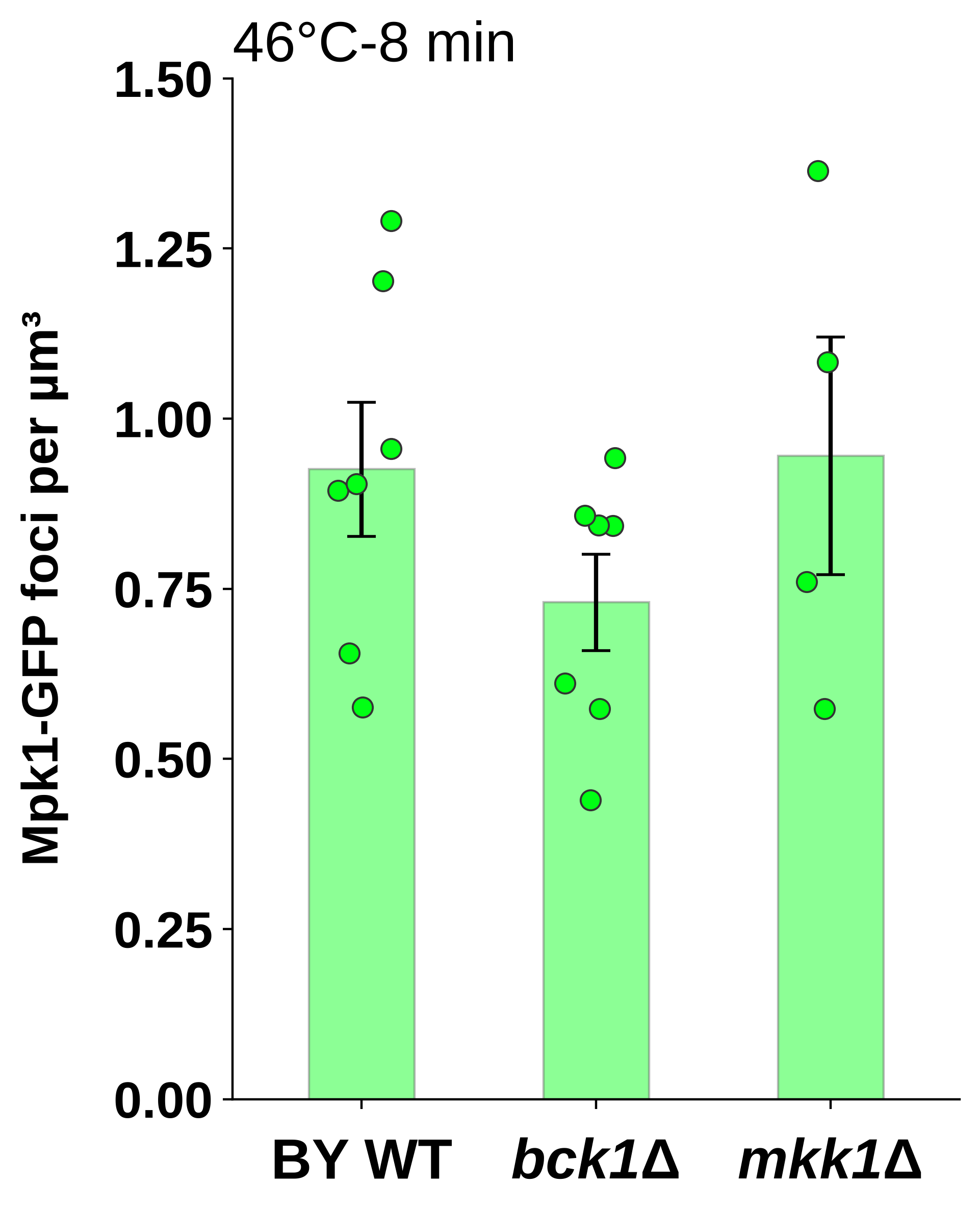

### Figure 5C and 5D.png

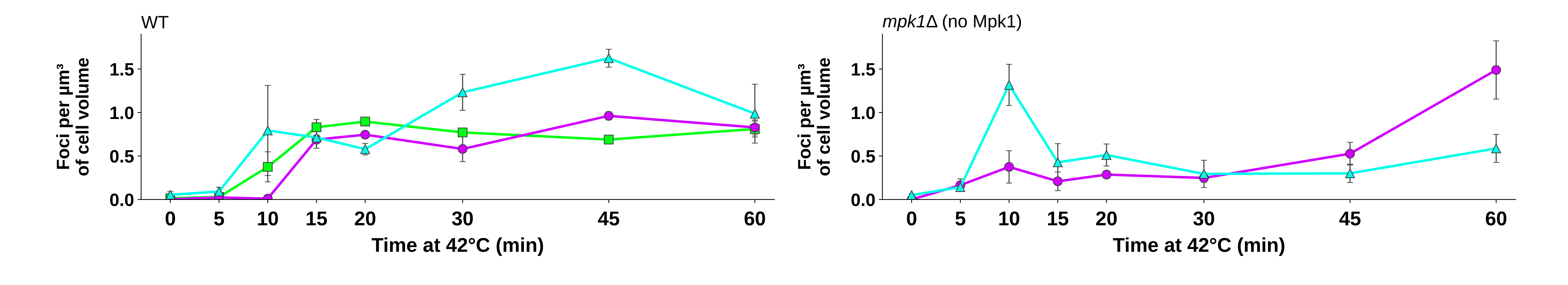

### Figure 5E and 5F.png

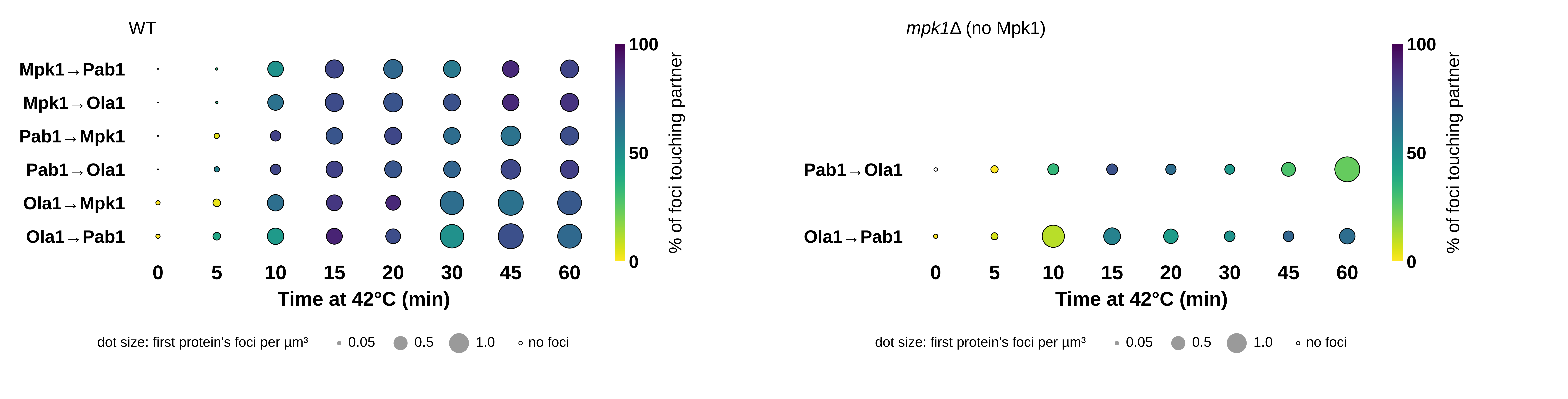

### Figure 5E.png

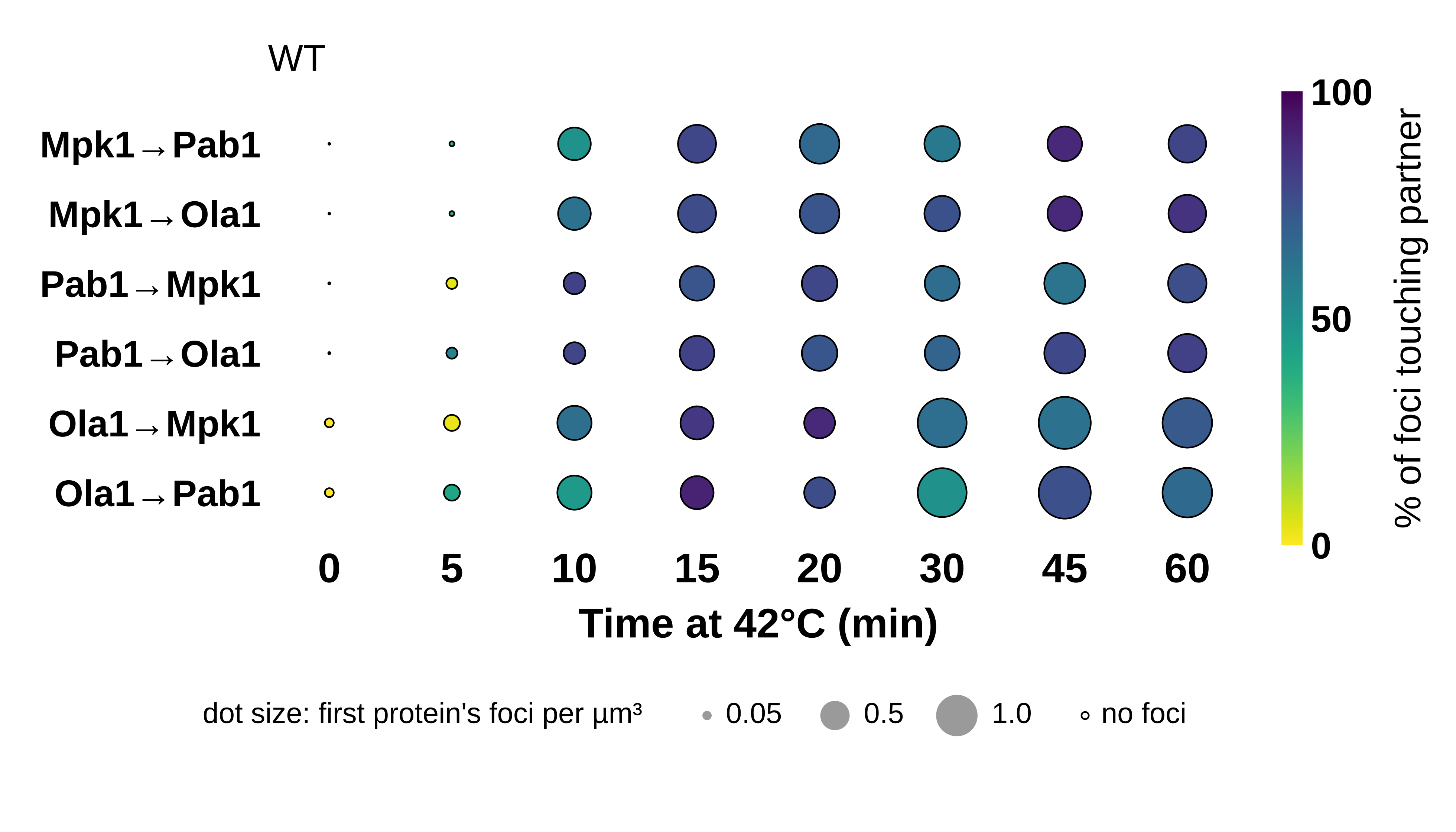

### Figure 5F.png

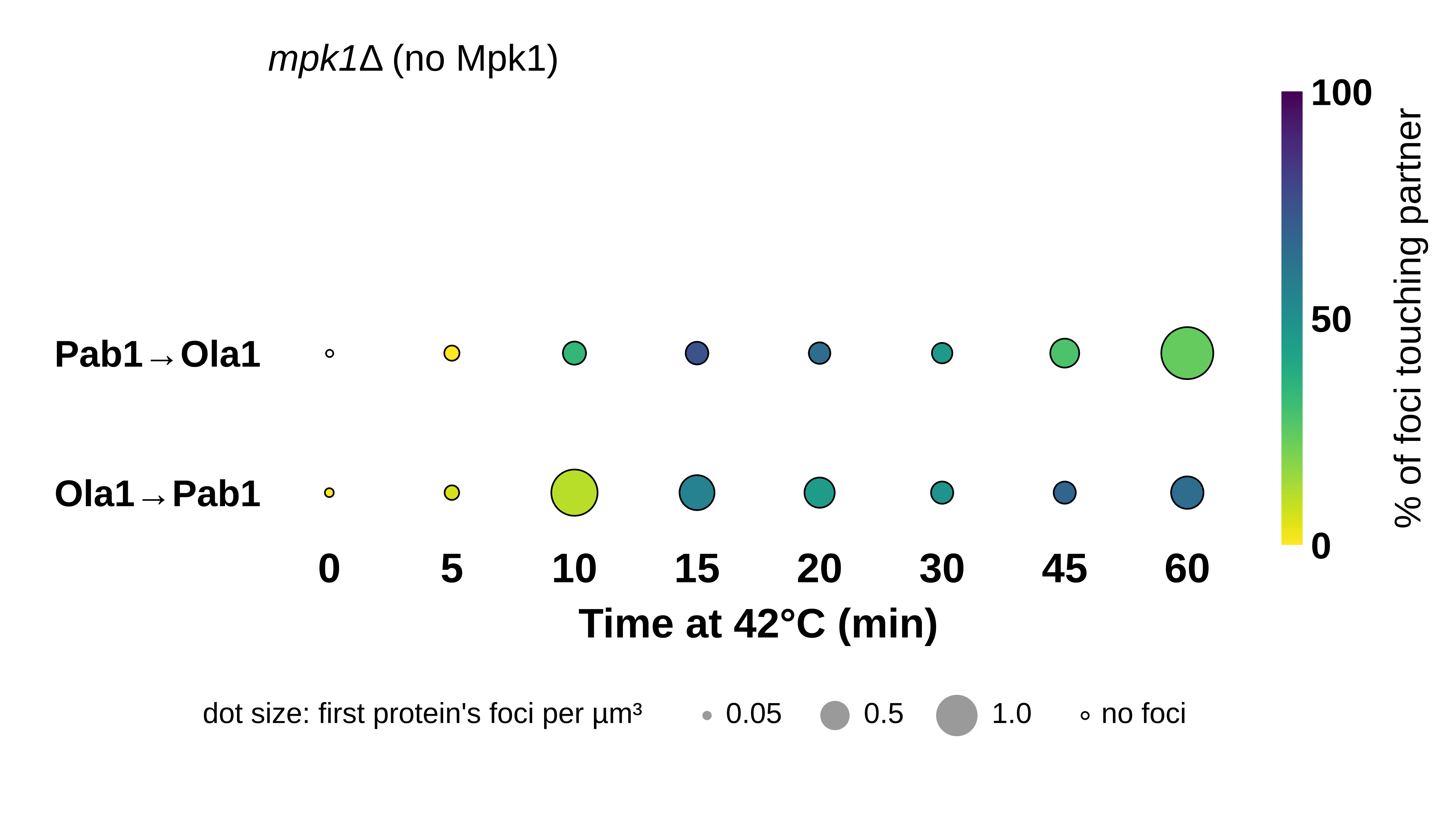

### Figure 6C and 6D.png

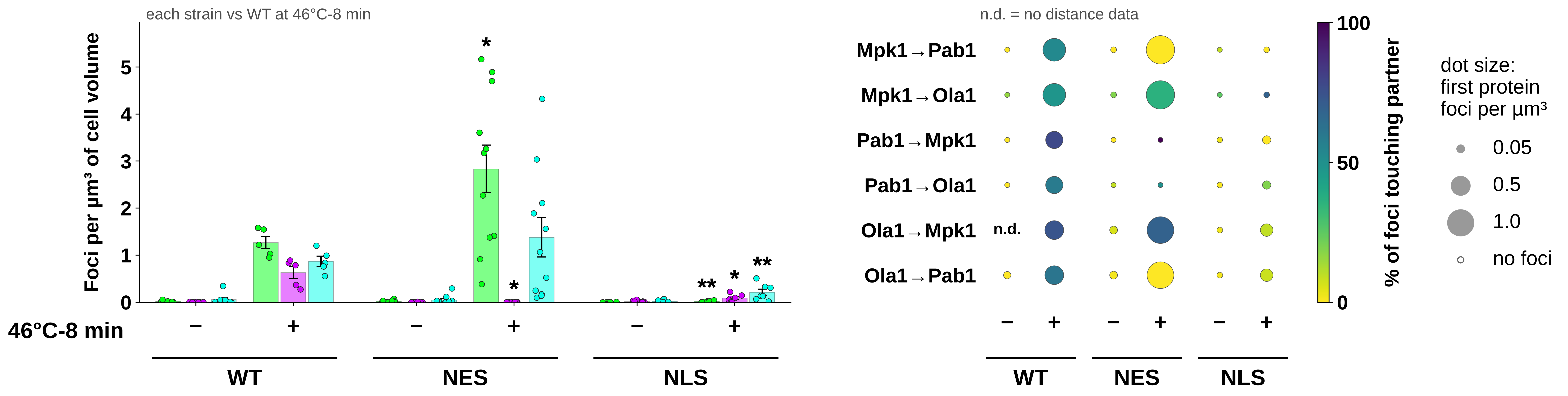

### Figure 6E.png

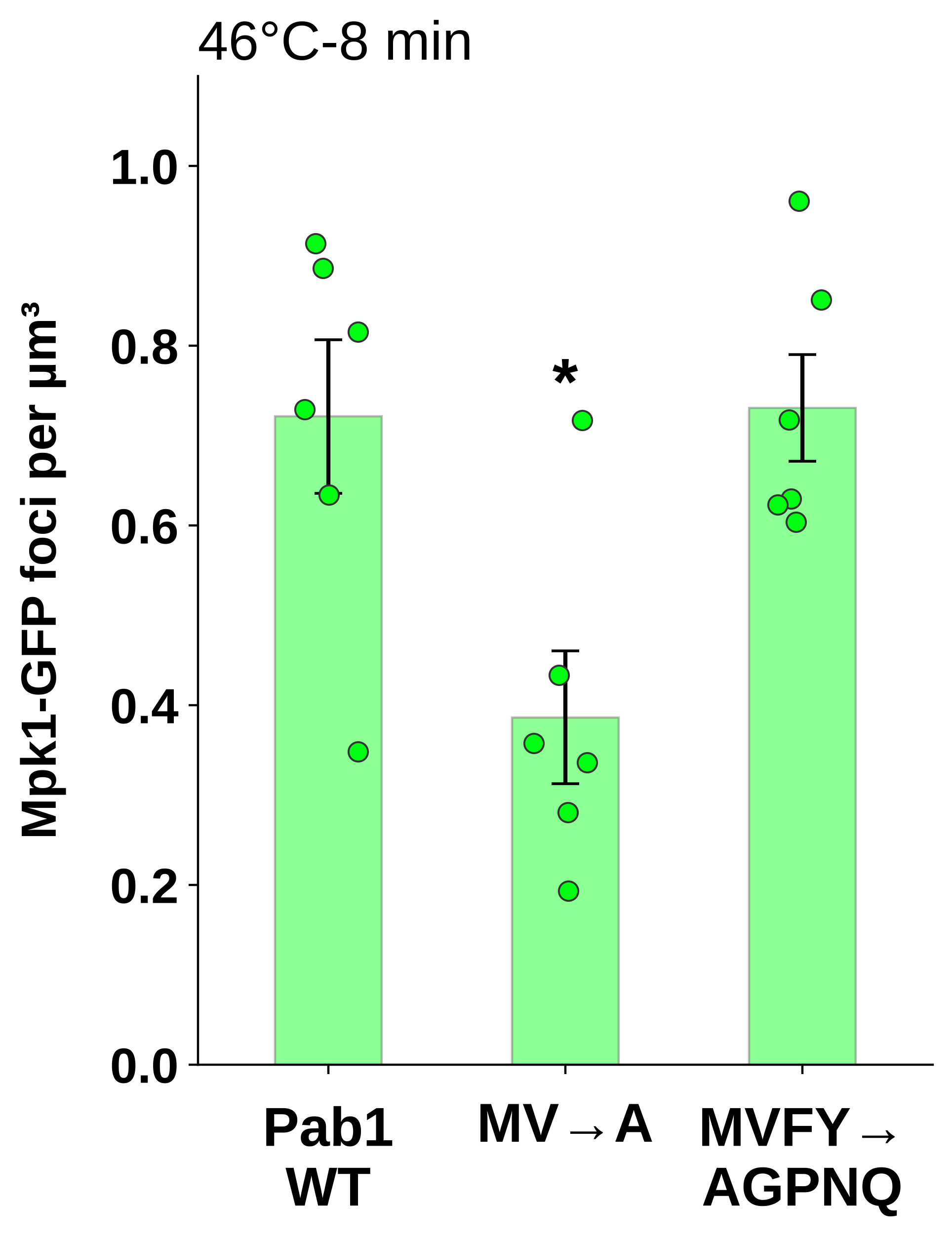

### Figure 6F.png

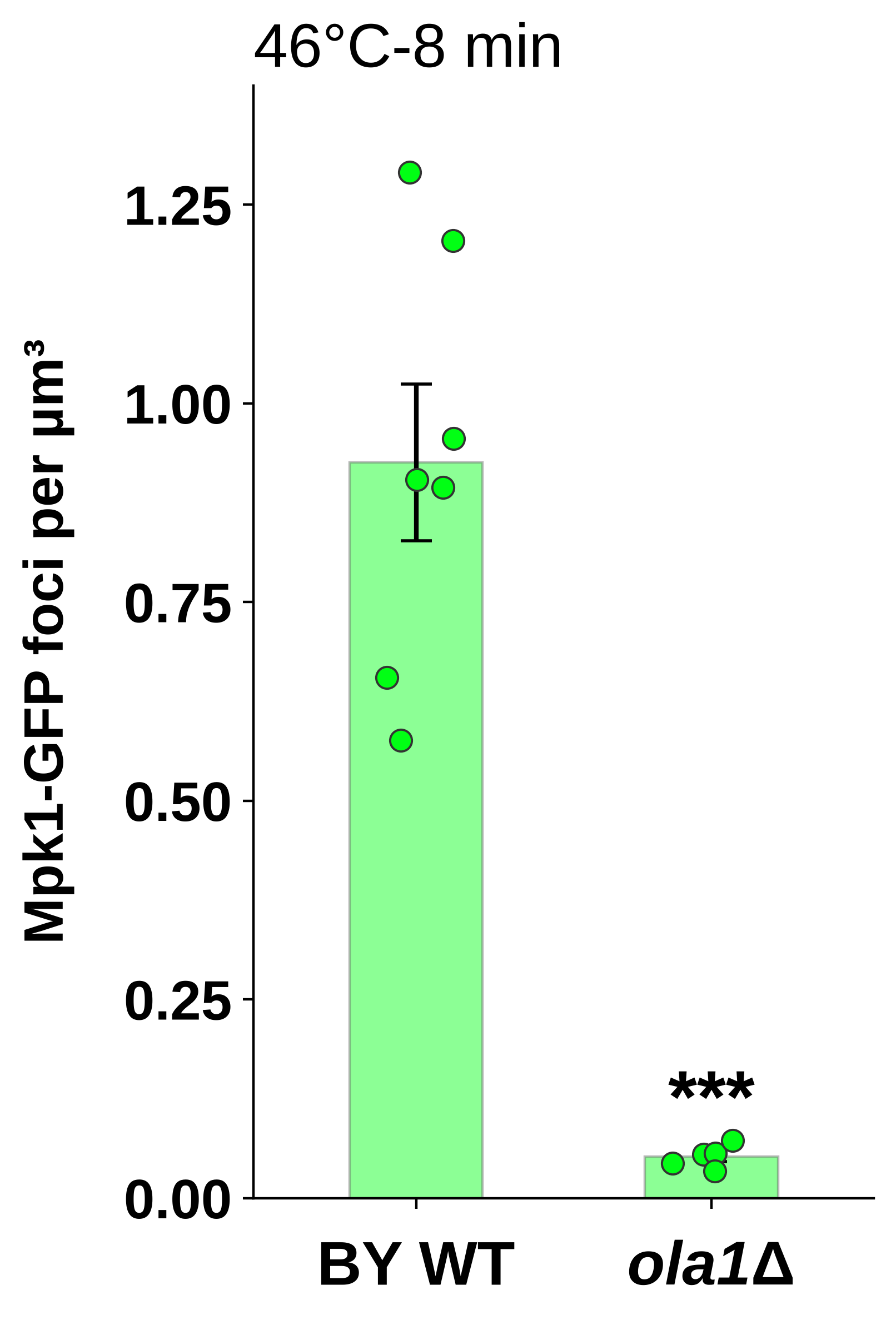

### Figure 7A.png

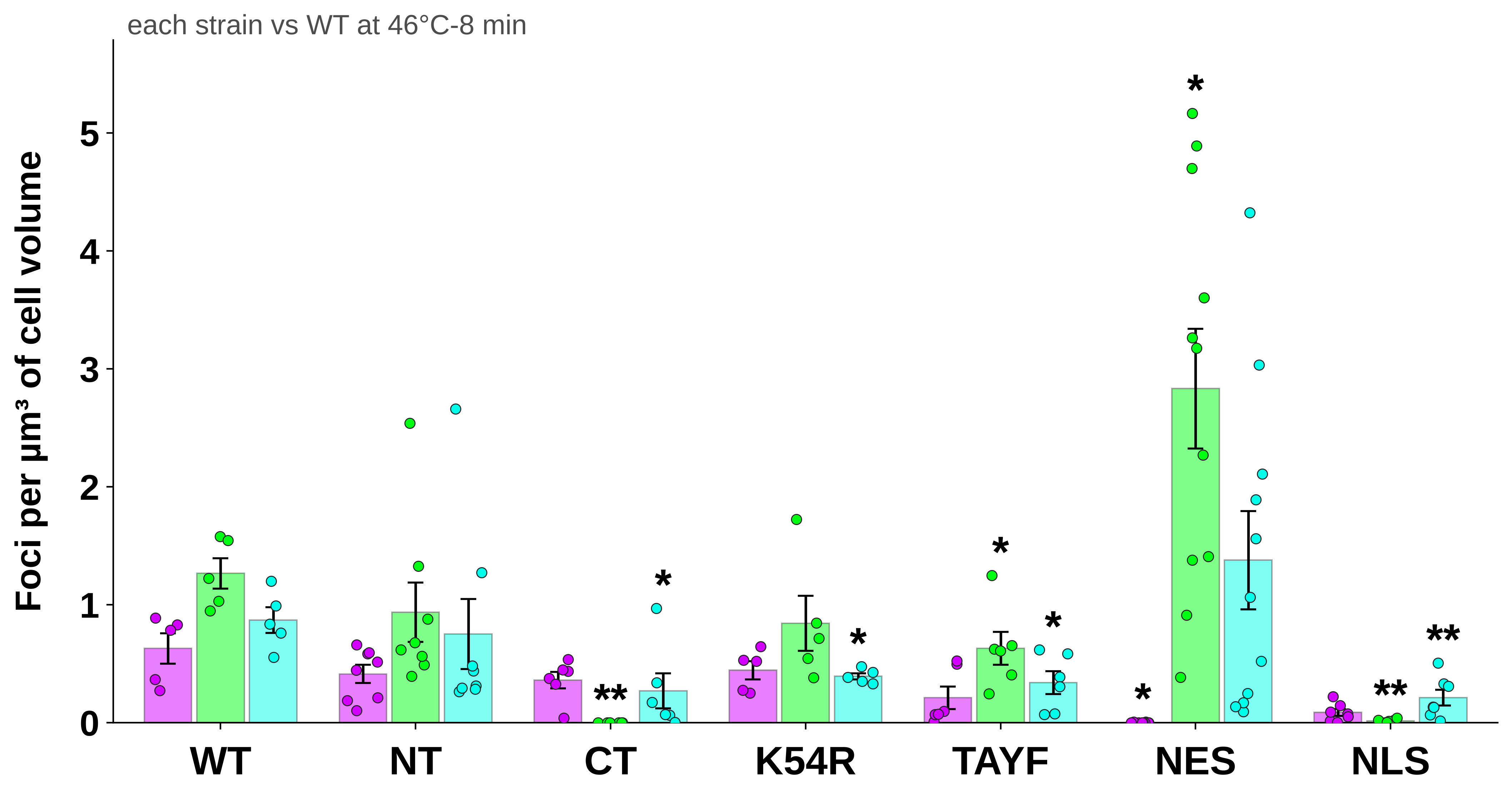

### Figure 7B.png

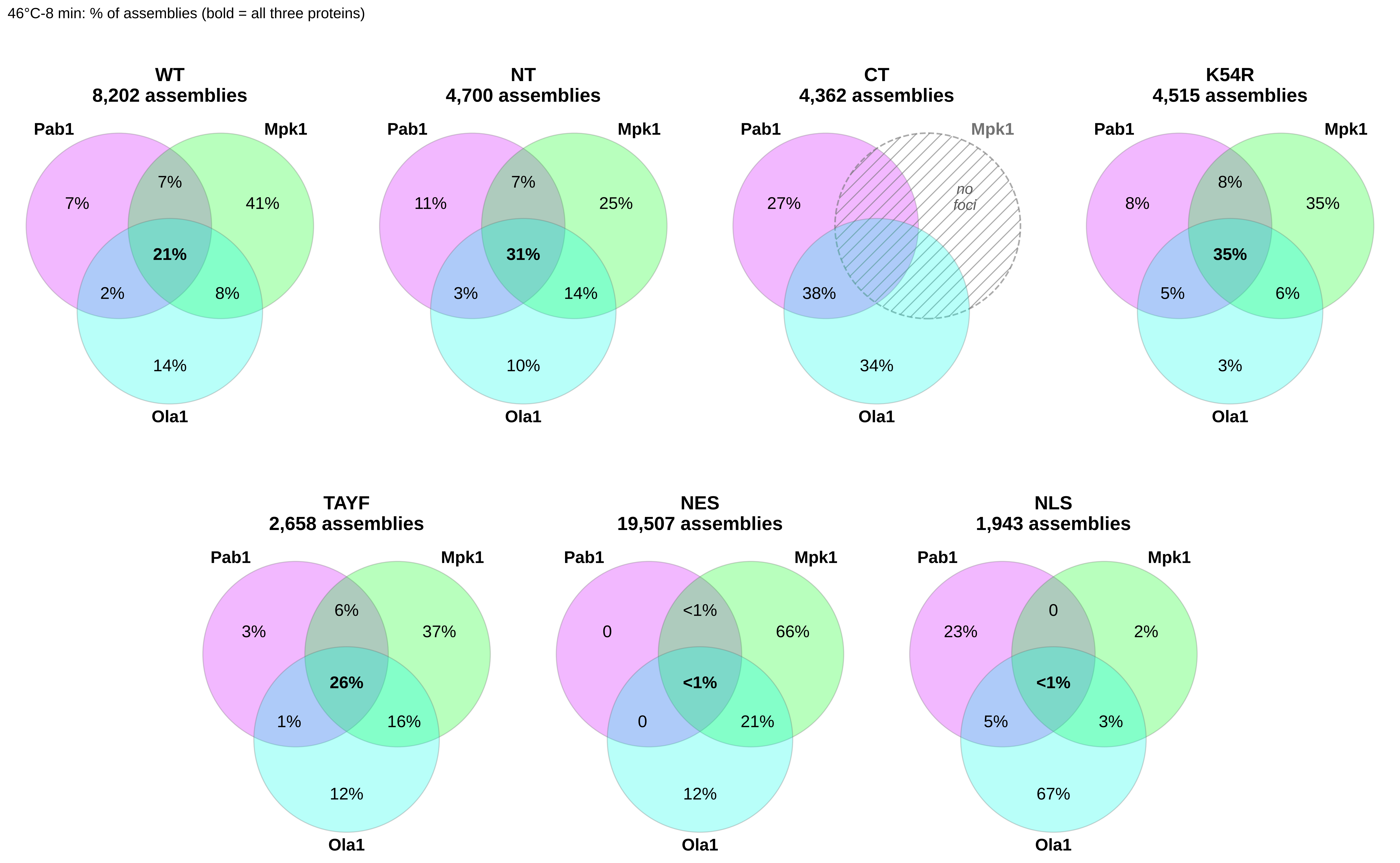
